# Structural intermediates reveal long range crosstalk coupling base repair status with DNA release in a (6-4) photolyase

**DOI:** 10.64898/2026.12.06.771792

**Authors:** Po-Hsun Wang, Yuhei Hosokawa, Yi-Chia Tseng, Nicolas Caramello, Lars-Oliver Essen, Junpei Yamamoto, Ming-Daw Tsai, Manuel Maestre-Reyna

## Abstract

(6-4)-photolyases use the energy of blue light to repair (6-4) photoproducts, UV-induced mutagenic DNA lesions. While this catalytic process was extensively surveyed by spectroscopy, the mechanism by which the repaired bases leave the active site remained inaccessible. Here, we employed a combination of limited illumination, cryo-trapping and fixed-target serial microcrystallography to characterise the events following the *in crystallo* light-driven repair of a (6-4) photoproduct by the bifunctional *Chlamydomonas reinhardtii* animal-like cryptochrome. We isolated three post-repair intermediates describing base return to the DNA duplex at near-atomic resolution. In the earliest intermediate, the presence of repaired bases in the active site triggered a series of protein conformational changes which later destabilised the protein-DNA complex. These findings provide key structural insight into how (6-4) photolyases couple DNA repair status with binding affinity of damaged vs. non-damaged DNA.

**GRAPHICAL ABSTRACT:** 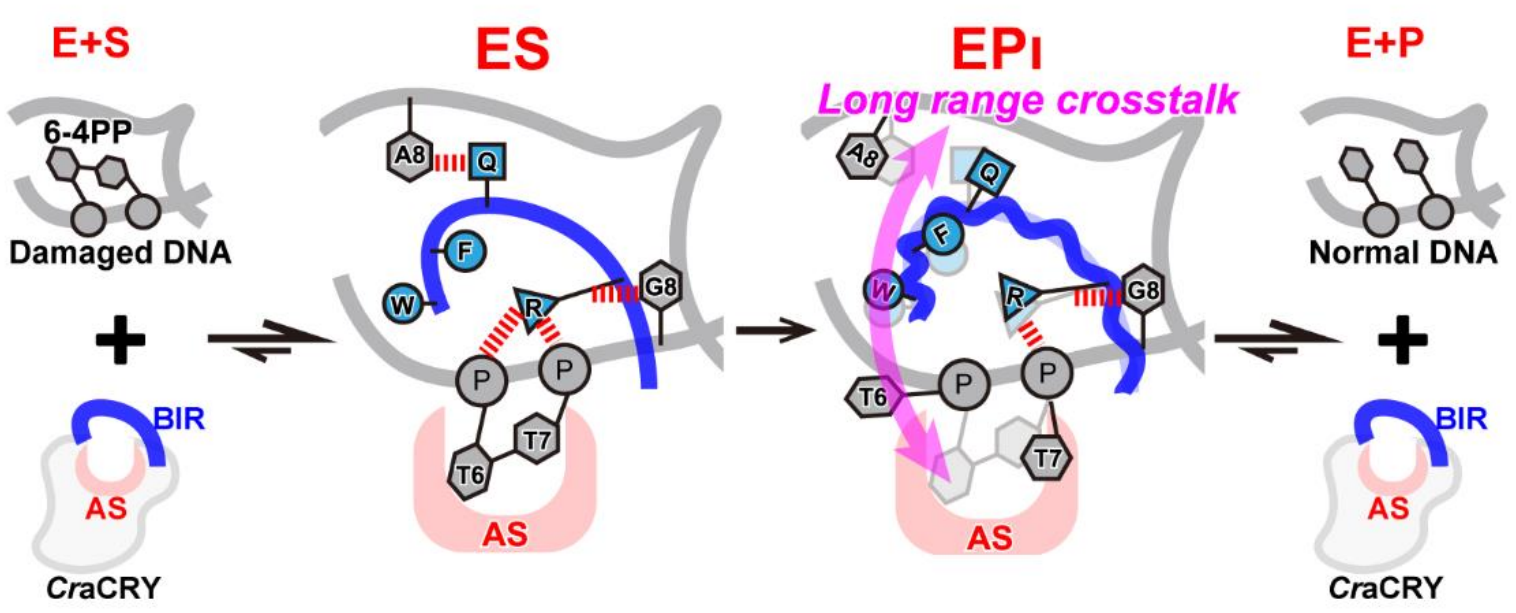

## INTRODUCTION

Upon exposure to UV radiation, DNA may suffer a variety of mutagenic photolesions, with neighbouring pyrimidine bases being mostly converted into either cyclobutane pyrimidine dimers (CPD) or (6-4) photoproducts (6-4PP) (Fig. 1A) (1). While CPDs are the major product of this photoreaction, 6-4PPs are more mutagenic, and therefore their effects are potentially more severe (2). Photolesion-specific DNA repair mechanisms have evolved in most organisms to counter the deleterious effects of UV-light, with photolyases representing a very ancient strategy (3–5). These flavoenzymes contain a flavin adenine dinucleotide (FAD) coenzyme as a light-absorbing redox centre and harness the energy of blue light to catalyse the repair of DNA photolesions, with CPD-photolyases (CPDPL) and (6–4)-photolyases (64PL) specialising in CPD and 6-4PP repair, respectively (3–7).

In both types, the catalytically active, fully reduced form of FAD (FADH^-^) is formed from the oxidised state (FAD_ox_) via two intramolecular, single electron transfer (ET) events (8, 9). This process, called photoactivation, can be fuelled by an external reducing agent, but necessitates light to occur (10). Once in the fully reduced, DNA-bound state, photon absorption initiates the repair reaction by exciting FADH^-^ (FADH^-^*), which injects a single electron into the nearby photolesion (11). The resulting radical photolesion then undergoes bond breaking to produce the repaired bases (Fig. 1A). The catalytic cycle ends with electron return towards the FAD (11, 12).

To initiate the DNA repair reaction cycle, both photolyase types must recognise the DNA damage and accommodate the lesion in their active site (AS). It is still unclear exactly what features of the DNA photolesion induce damage recognition, as photolyases lack a “reading head” region with which to interact with the damaged bases while they are still within the DNA duplex (13). It is well known that FADH^-^ is not required for efficient binding, but rather, for initiating catalysis (5). Once recognised, the damaged bases are flipped out of the DNA duplex and into the photolyase active site, resulting in a two nucleotide-long single stranded DNA locus called the unpaired bubble (14–17). In turn, the unpaired bubble is stabilised by the photolyase bubble intruding region (BIR) which in *Cr*aCRY corresponds to the loop between helices α18 and α19 (F407 to R413) (16, 18). Although BIR is not sequentially conserved between different photolyase subfamilies (18), all published photolyase co-crystal structures present one or more loops with BIR function (15, 18–20).

After catalysis, the repaired pyrimidines must flip back into the DNA duplex, releasing the protein-DNA complex. For CPDPLs, the complex release pathway, *i.e.* base flip back, BIR displacement and complex dissociation, has been studied in detail via time resolved serial femtosecond crystallography experiments (14, 17). In addition, crystallographic studies on a single-stranded DNA binding 64PL have recently confirmed the presence of an oxetane intermediate during 64PP repair (21, 22). However, the researchers were unable to follow the post-repair base return to the DNA duplex due to their use of photodamaged single stranded DNA as substrate (22). Accordingly, the complex relaxation mechanism of 64PLs remained largely unknown due to the challenge in obtaining either structural or spectroscopic data of the process.

Here, we used the animal-like cryptochrome from *Chlamydomonas reinhardtii* (*Cr*aCRY), a dual-function enzyme with 64PL activity (16), to elucidate 64PL post-repair events via cryo-trapping and fixed target serial crystallography of *Cr*aCRY-DNA complexes. Starting from oxidised microcrystals, and by providing limiting amounts of blue light and a reducing agent, we were able to determine three stages of complex dissociation at near atomic resolution: (I) base relaxation within the active site, (II) post-repair base flip-back and (III) DNA release from the complex. As with CPDPLs, flip back appears to occur sequentially, with the 3’ base being released prior to the 5’ one. In fact, directly after repair the 5’ base penetrates deeper into the active site, co-stacking with W401, and promoting BIR release and complex dissociation via protein-core mediated long-range interactions.

Overall, these structural data show the final stages in 6-4PP repair in exquisite detail, shedding light on a poorly understood portion of the 64PL repair mechanism. Crucially, it showcases how 64PLs utilise the increased conformational freedom of the repaired bases within the active site to modulate their affinity for damaged *versus* repaired DNA, cooperatively destabilising protein-DNA interactions as a consequence of successful DNA repair.

## MATERIALS AND METHODS

### Protein Expression and purification

Protein expression and purification was performed as previously published (16). In brief, an *Escherichia coli* BL21(DE3) culture bearing a pET28a-based construct that codes for *Cr*aCRYΔCTE (Uniprot entry A8J8W0) with its C-terminal extension (CTE, E496-E595) replaced by a histidine tag was grown in 2YT medium at 37 °C. When the culture reached an optical density of 0.4 to 0.6 at 600 nm the temperature was changed to 18 °C. Protein production was induced by adding 10 μM (final concentration) of IPTG. Cell pellets were harvested via centrifugation and lysed with an Emulsiflex-C5 homogeniser (Avestin) in lysis buffer (50 mM sodium phosphate, pH 7.8, 100 mM NaCl, 20% glycerol, a tip of a spatula of lyophilised DNase I and lysozyme). Heparin affinity chromatography (HiTrap 5ml Heparin HP, GE Healthcare) followed Ni-IMAC (Roche) purification of *Cr*aCRYΔCTE. Size exclusion chromatography (Superdex 200, GE Healthcare) was used as a final purification step to ensure sample monodispersity and solubilise the protein in protein buffer (20 mM Tris, pH 8.5, 200 mM NaCl).

### DNA synthesis

After initial co-crystallisation using a previously published DNA sequence failed to reliably produce large quantities of crystals (16), a small screen to improve crystallizability of *Cr*aCRY-DNA was performed. Here, a total of four distinct 6-4PP containing oligonucleotides (Table S1) were synthesised via solid-phase synthesis according to the previous report (23). These were then hybridised with commercially obtained complementary oligonucleotides (Genomics Ltd, Taipei, Taiwan, Table S1). Hybridisation occurred by heating up a 1:1 mix of photodamaged oligonucleotide with complementary strand to 95 °C, followed by slow cooling to 25 °C over a period of three hours.

### Co-crystallisation

As mentioned under section “DNA synthesis” initial crystallisation based on Franz et al. (16) failed to reliably produce crystals, possibly due to an unusual DNA crystal contact derived from the selected substrate sequence (Fig. S1). After screening of different oligonucleotide sequences (Table S1) and crystallisation conditions, we were able to grow large crystals (∼300 µm) by mixing a 10 mg/mL *Cr*aCRY solution with a 0.2 mM Overhang-1 6-4PP solution and crystallisation buffer (0.1 M MES pH 6.0, 20% PEG8000) in a 1:1:2 ratio. Initial crystals grew within a week. Although these crystals diffracted well, they were unsuitable for a serial crystallography approach due to their size. Additional optimisation via streak seeding produced small, ∼75 µm long crystals within three days after assay mixing.

To obtain reduced crystals, an oxidised, 10 mg/mL *Cr*aCRY solution as above was loaded into a COY systems anaerobic chamber, where it was supplemented with 80 mM dithiothreitol (DTT, BioShop). The sample was then illuminated for 30 minutes with an LED white light (Leica) at 4 °C to induce photoreduction, followed by removal of excess DTT via buffer exchange chromatography (BIO-RAD Micro Bio-Spin P-6 Chromatography column). To prevent oxygen contamination during crystallisation, the sample was then supplemented with sodium dithionite (SDT, Sigma-Aldrich) to a final concentration of 0.1 mM. The reduced *Cr*aCRY solution was then mixed with Overhang-1 6-4PP solution in a 1:1.3 molar ratio. After further mixing with crystallisation buffer in a 1:1 ratio and streak seeding as for oxidised crystals, reduced co-crystals grew at 22 °C within three days.

To determine if *Cr*aCRY remained reduced in the crystals, we also performed reoxidation experiments under aerobic as well as anaerobic conditions. A *Cr*aCRY solution was treated as above and then incubated at 22 °C for up to 67 hours either within the anaerobic chamber, or exposed to air. UV/Vis spectra were collected periodically by using a NanoDrop One spectrophotometer.

### Sample preparation

All samples were prepared on site at the Taiwan Photon Source 07A beamline under 650 nm safety light. Three distinct experiment types were conducted (dark, cryo-trapping, control), with data collection occurring immediately after sample preparation.

#### General preparation of crystal slurries

50 µL of crystal suspension were concentrated via centrifugation (8000 rpm, 5 minutes) using an Eppendorf Minispin Plus tabletop centrifuge. After careful decanting of 45 µL of supernatant and resuspension of crystals with a micropipette, 5 µL of 10x concentrated crystal slurry were ready for use.

#### Dark sample preparation

Dark crystals were used for determining the resting, non-activated co-crystal structure of the *Cr*aCRY-DNA complex. 4 µL of 10X crystal slurry mixed with 2 µL of pure glycerol for cryoprotection were loaded into a single sample holder loop (SWISSMXCM-SPINE), followed by removal of excess liquid with filter paper. Dark samples were then immediately frozen by plunging holder in liquid nitrogen.

#### Cryo-trapping sample preparation

4 µL of 10X crystal slurry were treated with 4 µL of photoreduction buffer (1:2 mother liquor:glycerol mix supplemented with 100 mM dithiothreitol). Dithiothreitol (DTT) acted here as a reducing agent for subsequent *Cr*aCRY *in crystallo* photoactivation. Treated crystal slurries were then loaded into a single sample holder loop (SWISSMXCM-SPINE), and excess liquid was carefully removed. Sample holders were then illuminated with a custom built 405 nm, 5 mW LED placed 10 cm away from the sample (Fig. S2) for a specific amount of time (4 s, 8 s, 16 s, and 32 s, nominal energy dosage on the sample holder is described in Table S2), followed immediately by plunging in liquid nitrogen. Illumination both activated *Cr*aCRY by inducing photoreduction of FAD to FADH^-^, and initiated DNA repair by further excitation of FADH^-^.

#### Control sample preparation

To exclude the possibility that *in situ* X-ray-derived reduction (24, 25) or other factors were responsible for DNA repair, we prepared a control sample. 4 µL crystal slurry were treated with 4 µL of control buffer (1:2 mother liquor:glycerol mix). The absence of DTT meant that there were no readily available reducing agents in the sample, and that therefore no photoactivation/DNA repair was expected (Fig. S3). Treated crystal slurries were then loaded into a single sample holder loop (SWISSMXCM-SPINE), and excess liquid was carefully removed. Sample holders were then illuminated with a custom built 405 nm, 5 mW LED placed 10 cm away from the sample for 32 s, followed immediately by plunging in liquid nitrogen.

#### Dark-reduced sample preparation

To exclude the possibility that conformational rearrangements observed in the BIR originated from FAD photoreduction instead of 6-4PP repair, crystals obtained as described in the Co-crystallisation paragraph were cryo-cooled under anaerobic conditions and safety red-lights, so as to prevent light-induced 6-4PP repair.

### Data collection

Sample holders were first screened for the presence of crystals by rasterising in steps of 40 µm with an X-ray focal spot of 30 µm and 12.7 keV photon energy (26). As SWISSMXCM sample holders have a 2 mm by 2 mm mounting surface, this represented a maximum of 2500 data collection points per preparation. Next, positions with at least 10 diffraction spots were selected for small-wedge data collection, with each dataset collected at ±5° of oscillation from the original orientation (27). A total of one hundred images were collected per dataset, with per dataset exposure of 10 MGy (28).

### Data processing

Data were processed with KAMO (29), a software for automated processing and merging of fixed-target serial microcrystal diffraction data. Briefly, KAMO first attempts to index and integrate each small wedge dataset individually with XDS (30). Successfully integrated data are then fed into BLEND (31), a software designed for hierarchical clustering of X-ray crystallographic datasets based on unit-cell parameter similarity. Finally, KAMO attempts to merge each cluster by XSCALE (30), providing a report on the data quality of each attempt. We then manually selected the cluster with best merging statistics for each preparation, as reported in Table S3. To keep sample preparation consistent, we attempted to construct each dataset from at least 300 individual small-wedge datasets derived from a single sample holder. We succeeded for *dark, 4s, 8s, 16s and control*. However, sample holders which had been illuminated for 32 s in the presence of DTT (*32s* dataset) resulted in only very few crystals per holder. Consequently, we were forced to construct *32s* from a total of 51 crystals derived from several holders. In good agreement with the *control* conditions not being able to elicit DNA repair, 387 individual crystals could be collected from a single sample holder after 32 s of illumination in the absence of DTT. Finally, because *dark-reduced* crystals were not illuminated, data from 359 crystals, derived from several sample holders, were used in the construction of the corresponding dataset. Small wedges originating from different holders were not separated at the clustering step. All data collection and processing statistics can be consulted in Table S3.

### Structural solution and refinement

#### Structural solution and refinement of dark coordinates

The *dark* dataset was solved via molecular replacement using Phaser (32) with a previously published *Cr*aCRY-DNA co-crystal structure (16) (PDB ID 6FN0) as search model. Since our substrate was not identical to the one in 6FN0, DNA terminal ends of the search model were removed to avoid clashes. The structural model was then further improved via a combination of automated and manual refinement with REFMAC5 (33, 34), phenix.refine (35) and Coot (36).

#### Rough determination of occupancy of DNA repair intermediates in other structures

As shown by the loss of diffraction power by crystals which were illuminated for 32 s in the presence of DTT, *in crystallo* accumulation of intermediate species is a gradual process which, when finished, may degrade the crystal lattice, resulting in loss of diffraction power. Therefore, achieving high-quality dataset with 100% occupancy of intermediate species can be challenging, and deconvolution of experimental datasets via extrapolation of active component structure factors may be necessary (37). Because extrapolation generally lowers data quality, it is crucial to only use it when necessary, *i.e.* when the occupancy of the activated fraction is low. To determine if a dataset should be solved directly, or if extrapolation was necessary, we first generated difference electron density (DED) maps (38) between it and *dark* (Fig. S3). DED maps are the gold standard for the analysis of time-resolved crystallographic data, since they are able to conclusively detect the presence of very low occupancy intermediates (14). On the other hand, we generated sigmaA weighted 2*m*Fo-*D*Fc omit maps of the 6-4PP moiety for each dataset (Fig. S3A for dark). Omit maps are traditionally used to demonstrate the presence of specific, dominant chemical species in the crystal lattice with minimum model bias. Thus, the presence of DED signals accompanied by an omit map showcasing the presence of the intact 6-4PP lesion, as was the case for the *4s* and *8s* datasets (Fig. S3B to E), are indicative of low occupancy intermediates which require extrapolation. Meanwhile, strong DED signals accompanied by omit maps which are not compatible with the 6-4PP moiety, such as those of the *16s* and *32s* datasets (Fig. S3F-I), are an indication that repaired DNA species have come to dominate the crystal lattice, and that therefore no extrapolation is required. Finally, for *control* (Fig. S3J and K) very weak DED signals indicative of less than 2% occupancy could be observed which, combined with 6-4PP-compatible omit maps, led us to treat *control* as *dark*.

#### Structural solution and refinement of 16s, 32s and control dataset

Datasets were solved by molecular substitution with REFMAC5 using the refined *dark* coordinates. Refinement occurred by REFMAC5 (33), phenix.refine (35) and Coot (36).

#### Extrapolation of low occupancy illuminated datasets (4s and 8s)

Dataset extrapolation was performed here according to previously established protocols and mathematical treatment (14, 25). Briefly, calculated structure factors were generated from the refined *dark* coordinates (Fc_dark_) with sfall (39), and the *dark* observed structure factors were scaled against them (Fo_dark_). Next, the *4s* and *8s* illuminated datasets (Fo_4s_ and Fo_8s_) were scaled against Fo_dark_ via SCALEIT (40). Bayesian weighted difference structure factors (wΔFo) between each of the illuminated datasets and the dark dataset were then prepared with sftools (39). Extrapolated structure factors were then generated by multiplying wΔFo by the occupancy factor N (N=2/occupancy) and addition to Fc_dark_.

Occupancy of the active fraction was estimated by extracting extrapolated negative residual density within 1 Å of dT7 C4 position of 6-4PP, and plotting it as a function of N (Fig. S4). When occupancy is overestimated, N is small, and either no, or very small residual negative density can be observed in the plot. When occupancy is underestimated, N is large, and residual negative density is large and depends linearly on N (14). The actual occupancy of the dataset can be found at the inflection point between these two behaviours (Fig. S4), and, as reported in Table S3 was 28.6% for *4s* and 33.3% for *8s*.

Because occupancies were relatively high, and consequently refinement statistics remained reasonable with the scalar approach described above, we did not perform a second round of vectorial extrapolation, which is advisable for very low occupancy intermediates.

#### Structural Refinement and solution of low occupancy illuminated datasets (4s and 8s)

Extrapolated datasets were solved by molecular substitution with REFMAC5 (33) based on the refined *dark* coordinates and further refined with phenix.refine (35) and Coot (36).

### Molecular dynamics simulation

#### Simulation setup

To evaluate the binding mode between protein and DNA for *dark* and *4s*, we performed molecular dynamics (MD) simulation using the AMBER22 program package (41). The initial coordinates of *dark* and *4s* were obtained from the corresponding crystal structures that we report here. To derive the amber force field parameters for the 6-4PP, the nucleobase moieties of dT6 and dT7 were capped at the N1 positions with methyl groups, and hydrogen atom positions were optimised at the B3LYP/6-31G(d) level using the Gaussian16 software package (42). The optimised structure was then subjected to the electronic structure calculations at the MP2/6-311++G(2d,2p) level to compute the electrostatic potential. RESP charges for the nucleobases were derived using the antechamber package and combined with the standard charge set for the sugar and phosphate moiety taken from the OL15 force fields (43) to construct the complete force field parameter. Because FAD should be in the FADH^-^ state for both *dark* and *4s* structures, we used the amber force fields for FADH^-^, which were generated by the geometry optimisation and electronic structure calculation at the B3LYP/6-31G(d) and MP2/6-311++G(2d,2p) level, respectively (44). Amber force field ff14SB and TIP3P water model were used for the proteins and water molecules. These parameters were applied with the tleap Amber tool (41) to our simulation boxes, where the protein-DNA complexes were solvated with a margin of at least 12 Å from the complexes to the box boundaries and neutralised by adding sodium ions. The total atom number for *dark* and *4s* were 84888 and 86836, respectively.

#### Simulation protocols

Energy minimisation for each system was performed for 5000 steps using the Sander module, with a force constant of 10 kcal mol^−1^ Å^−2^ imposed on the heavy atoms of the protein-DNA complex. After that, energy minimisation of all atoms was conducted for 10000 steps without any restraints. To raise the temperature from 0 to 300 K, MD simulation was performed for 100 ps using an NVT ensemble (*T*=300 K), followed by the equilibration run for 1 ns with an NPT ensemble (*P* = 1 atm and *T* = 300 K). Finally, MD simulation with an NPT ensemble (*P* = 1 atm and *T* = 300 K) was performed for 50 ns as the production run. In all the MD simulations, a time step of 2 fs was used, and the SHAKE algorithm was used for constraining the bond length involving hydrogens (45), and periodic boundary conditions were applied with the particle mesh Ewald method (PME) to compute the long-range interactions (46).

#### Binding free energy estimation

The MMPBSA.py program was employed to estimate the binding free energy between DNA and protein in a pairwise-residue manner using the molecular mechanics/generalised Born surface area (MM/GBSA) method (47). Because both *dark* and *4s* structures reached stable RMSD values for Cα atoms by 30 ns (Fig. S5), the MM/GBSA analysis was done for 200 snapshots in 30-50 ns (Fig. S5, Table S4).

### Data visualisation

To visualise the flip-back process, we defined the dT6-flip and dT7-flip angles, which compare the initial, *dark*, state of the bases with their positions after illumination (Fig. S6). To simplify reading of angles, we define rotation *out of the active site* as positive, while *into the active site* as negative. To determine the unpaired bubble volume, we used the *MoloVol* software (48). All structural figures were prepared with PyMOL (49). Isomorphous DED maps were generated with the phenix isomorphous difference map tool (35), while sigmaA weighted *m*Fo-*D*Fc and 2*m*Fo-*D*Fc maps were prepared by performing three cycles of rigid body refinement with *dark* coordinates against the corresponding illuminated dataset.

#### Difference density integration

Isomorphous difference density maps calculated between the *dark* dataset and the four cryo-trapped datasets were calculated on the same real-space grid (with a sampling rate of 5 points/Å) using the python package *gemmi*. Then, for each map, the negative and positive electron density values of all voxels within a radius of 3 Å of atoms from the DNA strands in the *dark* model were summed, separately.

#### Correlation coefficient heatmap

Voxels used for the density integration analysis above (within 3 Å of the DNA strand atoms in the *dark* model) were dumped in a vector for each map. Pairwise Pearson correlation coefficient between these vectors were calculated between them.

## RESULTS AND DISCUSSION

### Global structural changes after 6-4PP repair

As with any enzymatic reaction, DNA repair by *Cr*aCRY involves at least three steps, *i.e*. formation of the enzyme-substrate complex (E+S → ES), transformation of ES into the enzyme-product complex (ES → EP), and release of the product by dissociation of EP (EP → E + P) (Fig. 1B). In good agreement with previous reports on the *Cr*aCRY-DNA complex structure (16), our oxidised co-crystals featured pre-formed ES in *dark* (Fig. 1C), in which the 6-4PP moiety was bound near the FAD co-factor in a protein pocket composed of W294, H357, H361 and W401 (Fig. 1D). Meanwhile, *Cr*aCRY’s BIR, corresponding to the F407 to R413 loop, occupied the unpaired bubble (Fig. 1E). The BIR loop contained a lock triad (Q410/F412/R413) which, in class II CPDPL *Mm*CPDII, had been shown to both prevent unpaired bubble collapse, and to modulate complex release via the interaction between arginine and the photolesion phosphate backbone (18). Despite no sequence similarity, functional conservation between *Cr*aCRY’s and *Mm*CPDII’s BIR lock was remarkable (Fig. 1E and S7), with *Cr*aCRY’s Q410 interacting via π-stacking and hydrogen bonding with photolesion complementary base dA8’ (equivalent to *Mm*CPDII’s R429-dA8’), F412 stacking with dC6’ (W431-dG6’ in *Mm*CPDII), and R413 forming a salt bridge with the photolesion backbone phosphate, as R441 did in *Mm*CPDII. Finally, the oxidised co-crystal structure remained invariant when compared to a dark-adapted, fully-reduced *Cr*aCRY-DNA complex (Fig. S8), tying any conformational changes observed during the cryo-trapping experiments described below to DNA-repair, not FAD photoreduction.

In good agreement, when oxidised crystals were illuminated in the presence of a reducing agent, light-induced changes clustered on the bound DNA and its vicinity, as highlighted by strong difference electron density (DED) peaks within the nucleic acid moiety (Fig. 1F-H). Meanwhile, the *Cr*aCRY protein remained largely invariant (RMSD against *dark* of 0.147 Å for *4s*, 0.206 Å for 8s, and 0.168 Å for *16s* over 457 common Cα atoms). In support of DNA repair necessitating photoreduction, no prominent DED peaks could be observed when the sample was illuminated without reducing agent (Fig. S9A), suggesting that no detectable X-ray mediated DNA repair occurred (15). Here, the extent of changes was clearly dependent on illumination time (Fig. S10A) with 4 to 8 s resulting in DED features being mostly localised around the 6-4PP and its environment (Fig. 1F-G). Illuminating for 16 s produced DED negative peaks which engulfed the entirety of the dark state DNA molecule (Fig. 1H), strongly supporting partial complex dissociation progressing from the central 6-4PP locus towards the periphery of the double-stranded DNA molecule (Fig. 1F to H). Accordingly, refinement of the 5’ DNA arm was not possible in the *16s* structure due to lack of electron density, as it had become completely flexible. We identified *16s* as an intermediate stage between EP and E+P, [E+P] (Fig. 1B). In fact, the unpaired bubble of [E+P] had partially collapsed, with dG5 too flexible to be refined, while the BIR lock had been rendered dynamic, as R413 also was too flexible for unique refinement (Fig. 1E). Opening of the BIR lock in [E+P] also resulted in suboptimal stacking of both Q410 with dA8’ and F412 and dC6’, as the protein residues rotated by 71.9° and 15.4° along their χ_1_ angles, respectively. Despite the conformational flexibility of the DNA double helix in [E+P], complex release had not yet been completed, as parts of the 3’ arm could still be observed in *16s* (Fig. 1H).

Increased exposure to 405 nm light by 32 s resulted in the vast majority of crystals dissolving, possibly due to formation of the fully dissociated E+P state (Fig. 1B) collapsing the 2_1_ crystal symmetry axis, in which DNA was an important participant (Fig. S1). The resulting *32s* dataset was constructed from only 51 sub-datasets collected from several loops (Table S3) and its DED signals and structure did not differ much from *16s*, with a correlation coefficient (CC) of 0.91 between them (Fig. S10B, Fig. 1H vs Fig. S9B and Fig S3G vs Fig. S3I). We therefore suggest that the partially released [E+P] state remains the last stage in the 6-4PP post-repair process that can be captured via our cryo-trapping strategy within the lattice, with structural changes initiated near *Cr*aCRY’s active site having propagated mostly towards the DNA’s 5’ arm.

**Figure 1:**
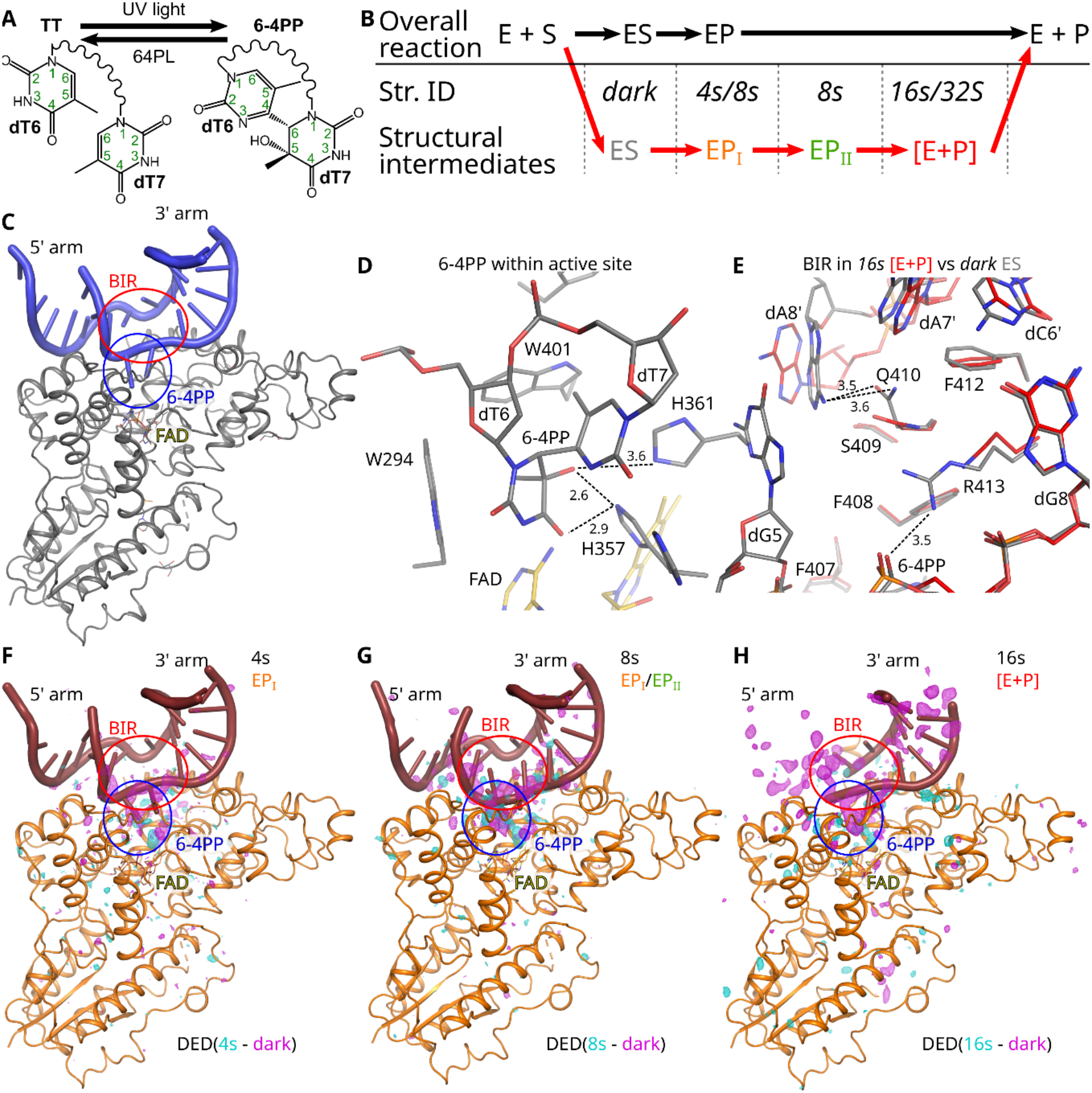
Overview of structural changes after *Cr*aCRY mediated 6-4PP repair. (A) Schematic structural formulas of two neighbouring dT6 and dT7 thymine bases (TT) which react to (6-4)-photoproduct (6-4PP) upon irradiation with UV light, which in turn is repaired by 64PL. DNA backbone is shown as a continuous wavy line. (B) Reaction overview. Overall reaction shows the general steps for an enzyme catalysed reaction, *i.e.* enzyme (E) and substrate (S) combine to form the enzyme-substrate complex (ES), which then reacts to the enzyme product complex (EP). The reaction is over when the product is released, and the enzyme is ready for a new reaction cycle (E+P). Structure identifiers (Str. ID) correspond to the structures/datasets presented in this work. In these structures, we characterised a set of post-repair structural intermediates (EP_I_, EP_II_ and [E+P]). (C) Overview of dark structure as a cartoon representation with protein in grey, the DNA in blue, and the FAD moiety as a gold stick model (FAD). The BIR/unpaired bubble region is marked by a red circle, while the 6-4PP-occupied active site by a blue one. Both in overall topology, and in detailed features, *dark* shows no significant differences from the previously published *Cr*aCRY-DNA complex structure (16), nor with a fully reduced structure (Fig. S8). (D) Detail of the 6-4PP-occupied active site with both 6-4PP and relevant interacting residues as grey stick models, as well as the nearby FAD (gold). All interatomic distances are shown in Angstrom. (E) Detail of the BIR and unpaired bubble of *dark* (grey) vs. the *16s* structure (red), which contained the [E+P] intermediate. All relevant protein and DNA elements, including 6-4PP, are shown as stick models. (F-H) Overall structural changes in *4s* (F), *8s* (G), and *16s* (H), representing EP_I_, EP_I_/EP_II_ mix, and [E+P], respectively. Protein and DNA moieties for each individual illuminated structure are shown in orange in the same orientation as in (C). Additionally, 3.5σ contoured DED maps are shown with positive values in cyan, while negative in magenta. Fig. S9 shows equivalent representations of *32s* and *control*.

### Local structural changes after 6-4PP repair

By comparison to the extended DED features in [E+P] (*16s*), the strongest DED features of *4s* and *8s* were confined to the vicinity of 6-4PP (Fig. 1F-H, 2A and Fig. S11). The relatively low cross-correlation coefficient between these datasets and also with *16s* (Fig. S10B) was indicative of significantly different DED patterns in the three snapshots, suggesting that we had captured distinct EP states in *4s* and *8s*. Indeed, the limited photon dosage of *4s* permitted the refinement of intermediate EP_I_ (Fig. 2B), where 6-4PP had already been repaired (Fig. 2A and Fig. S11A). Since 6-4PP repair involves breaking of the 6-4 covalent bond between the two damaged thymines (dT6 and dT7 for 5’ and 3’ moieties, respectively, Fig. 1A), in EP_I_ the repaired bases became less constrained, which allowed dT7 to swivel by 14.3° along the dT7-flip angle (Fig. 2B and C, Fig. S11A, angle defined in Fig. S6). The base was unable to fully exit the active site because two water molecules occluded its path between L358 and P238 (Fig. 2C). To us, this suggested that full release of dT7 required partial dehydration of the two residues by displacing these stable waters. Meanwhile, the 5’ thymine (dT6) burrowed deeper into the active site (Fig. 2A, dT6-flip of -26.5°, defined in Fig. S6). The site left vacant by dT6 in EP_I_ still contained three non-continuous DED peaks, which we interpreted as new water molecules having gained access to the active site (Fig. 2B and S11A). dT6 inward motion profoundly altered its interaction network, as it stacked with W401, pushing against it and forcing it to shift by 0.6 Å (Fig. 2A and Fig. S11). Simultaneously, H357, which had presented two equally populated alternative conformations in ES (Fig. 1D), now occupied a single position which allowed it to interact directly with O4 of dT6 (Fig. 2B), while the H361 side-chain rotated by 16° along its χ_1_ torsion angle, thus orienting its Nε atom towards dT6 O2 (Fig. 2B). Interestingly, both H357 and H361 have been unequivocally connected to 64PL catalytic activity (12, 16, 20, 50). Our *4s* structure now clearly links both histidines, along with W401, to post-repair stabilisation of dT6 in the EP_I_ stage. Breakage of this post-repair dT6 interaction network represents an energy barrier to the base exiting the active site. Similarly, dT7 active site exit also necessitates overcoming an energy barrier, *i.e.* displacement of the water molecules in the L358/P238 crack. Binding free energy estimation via molecular dynamics simulations (Fig. S5) indicated that the EP_I_ dT6 and dT7 interaction networks contributed -3.29±0.1 kcal/mol and -0.92±0.14 kcal/mol, respectively, to the *Cr*aCRY-DNA binding energy (Table S4), explaining the existence of the EP_I_ intermediate as a kinetically trapped state. The relative differences in binding free energy between dT7 and dT6 also suggest that active site exit may not be simultaneous. dT7, having to overcome a much lower energy barrier, may exit the site first, followed by dT6.

**Figure 2:**
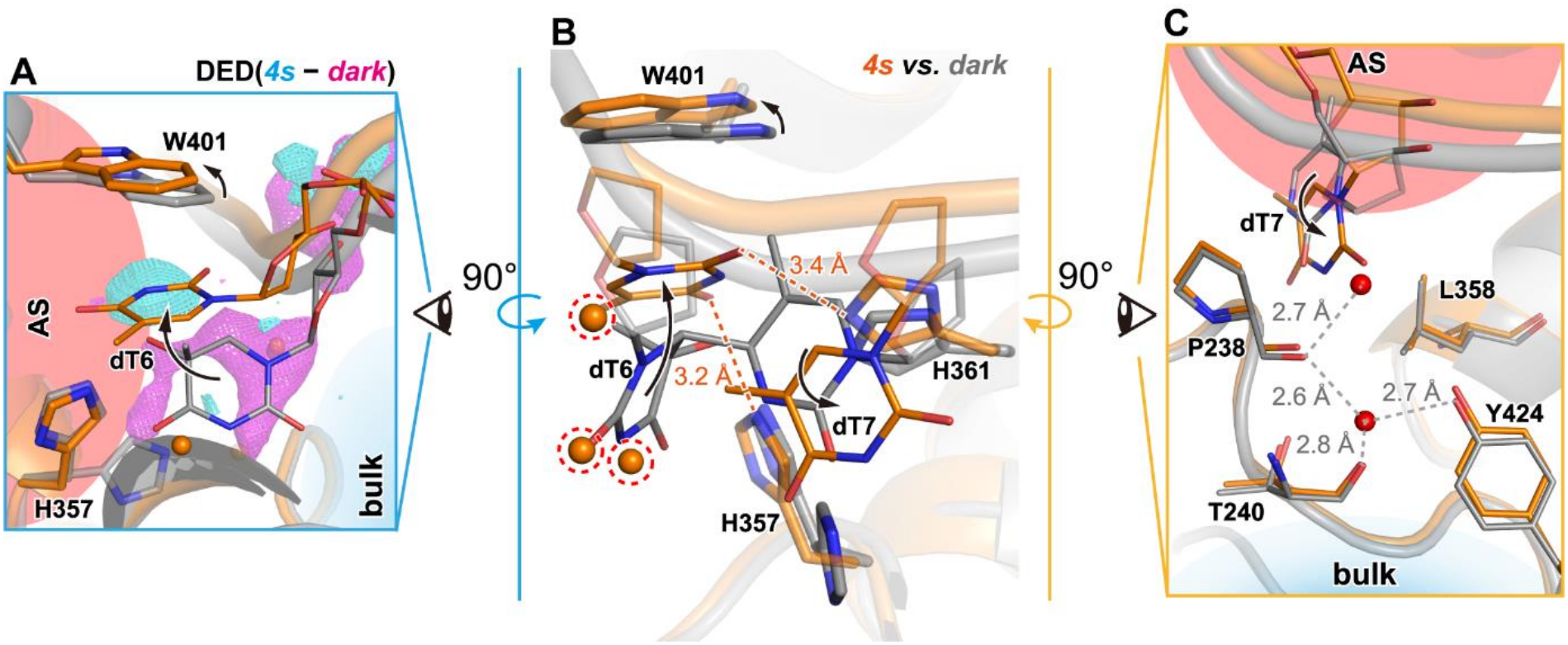
Structural details of the Enzyme-Product intermediate I (EP_I_). (A) Detail of the repaired dT6 base in the *4s* structure (orange) superposed over the *dark* structure (grey). Protein and DNA backbones are shown as cartoons, with key residues as stick diagrams. Surrounding the dT6 positions, a 3.5σ contoured experimental DED(*4s-dark*) map is shown in a mesh representation with positive peaks in cyan and negative ones in magenta. For orientation purposes, the active site region is highlighted by a red circle (AS), while solvent exposed regions (bulk) by a pale blue circle. Water molecules belonging to *4s* are shown as orange spheres. Panel A corresponds to a 90° counter clockwise rotation from panel B. (B) General overview of the *4s* active site harbouring EP_I_ (orange) compared to the dark structure (grey). Structural changes are highlighted by curved arrows pointing from the *dark* to the *4s* position, while relevant interatomic distances in the *4s* structure as dotted orange lines. Structural elements are represented as in A. (C) Detail of the L358/P238 crack showing the possible dT7 egress pathway. Structures are shown as in A, with red spheres corresponding to water molecules bound to the *dark* L358/P238 crack. Panel C corresponds to a 90° clockwise rotation of panel B. For simplicity, DED maps are not shown in panel B or C; they can be consulted in Fig. S11.

### Active site egress of repaired bases and BIR displacement

After overcoming the EP_I_ energy barrier, repaired bases continued their flip back towards the DNA duplex. By increasing the photon dosage, we could cryotrap the flip back intermediate EP_II_ (Fig. 3A) in the *8s* structure where it coexisted with EP_I_ (Fig. S12A). In EP_II_, both dT6 and dT7 had completely left the active site (Fig. 3A), which did not undergo dramatic remodelling compared to *4s* (Fig. 3B and Fig. S12). Here, H357, H361 and W401 occupied the same positions as in *4s*, and only W294 moved into the active site in *8s* compared to *4s* by rotating its indole ring by 12.9° (Fig. 3B vs. Fig. S12A). We propose that active site invariance is the result of *8s* still being partially occupied by EP_I_, with W294 rotation being a response to partial depletion of the dT6 EP_I_ conformation.

Similarly to previous analysis of complex release in class II CPDPL *Mm*CPDII (14, 17), dT6 and dT7 exit from the *Cr*aCRY active site was followed by partial entry into the unpaired bubble, which was characterised by π-stacking of dT7 with neighbouring base dG8, as well as by disturbing the BIR lock interaction network (Fig. 3A). Here, dT7 hydrogen-bonded with BIR lock residue Q410, which rotated by 103° along its χ_2_ angle, allowing two water molecules to enter the unpaired bubble between Q410 and dA8’ (Fig. 3A). Meanwhile, flip-back of dT7 by 181.1° broke the R413-dT7-phosphate salt bridge in EP_II_ (Fig. 3A and 1E), thus rendering R413 fully dynamic. As with *Mm*CPDII (14) and *X. laevis* 64PL (*Xl*64PL)(23), interfering with the arginine-photolesion interaction committed the *Cr*aCRY-DNA complex towards product release, completely releasing the BIR lock, and yielding [E+P] (Fig. 1E and H).

**Figure 3:**
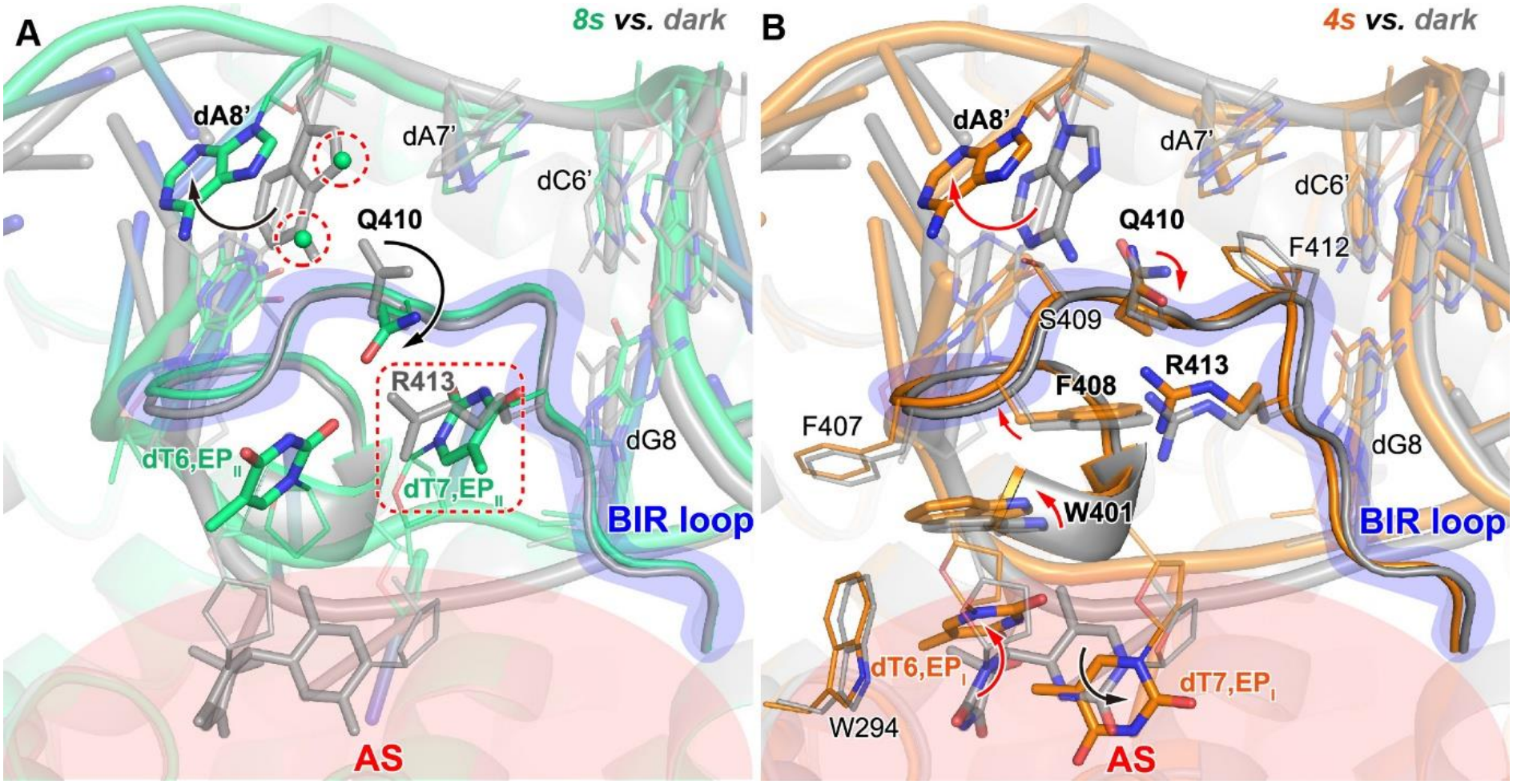
Post-repair BIR and unpaired bubble dynamics. (A) Comparison of active site and BIR in *8s* harbouring EP_II_ (green) *vs.* dark structure (grey). Protein and DNA backbones are shown as cartoons, while key residues as stick diagrams. The *Cr*aCRY active site (AS) is delimited by a red circle, while the BIR loop is highlighted with a blue silhouette. Water molecules present in *8s* but not in *dark* are shown as green spheres. Changes in side-chain orientation are highlighted by curved arrows pointing from the *dark* to the *8s* position. Importantly, the *8s* structure contained both the EP_I_ and EP_II_ intermediates (Fig. S11), whereas here we only show EP_II_. For a full view including both alternative conformers, refer to Fig. S12A. (B) Detail of the EP_I_ containing *4s* active site and BIR superposed over *dark* coordinates. *4s* coordinates are shown in orange, while *dark* in grey. Red arrows mark the proposed pathway for active site-to-BIR cross-talk. Although, for simplicity of representation, no DED maps are shown here, they can be consulted in Fig. S12.

### Propagation of active site structural changes towards the bubble intruding region

Superficially, priming of complex dissociation in 64PL *Cr*aCRY appears similar to CPDPL *Mm*CPDII (14), *i.e.* BIR lock release only occurring after dT7 exit from the active site (Fig. 3A). However, closer inspection of the EP_I_ intermediate strongly supported that *Cr*aCRY-DNA complex release was initiated during EP_I_, with the bases still harboured within the active site (Fig. 3B). This constitutes a marked difference with product release in the Class II CPD photolyase *Mm*CPDII, which only takes place after both repaired bases have left the protein’s active site (14). In *Cr*aCRY’s EP_I_, two of the three lock residues (R413 and Q410) had undergone structural changes which destabilised the *Cr*aCRY-DNA complex, with R413 receding 1.1 Å (3.5 Å in dark vs. 4.6 Å in EP_I_) away from the dT7 phosphate backbone. Despite this, our molecular dynamics simulations show a slightly more stable R413-dT7-phosphate salt bridge (-2.02±0.07 kcal/mol in *dark vs.* -5.73±0.35 kcal/mol in EP_I_) and a much stronger interaction between R413 and unpaired bubble-adjacent base dG8 (-5.91±0.07 kcal/mol in *dark* to -16.63±0.15 kcal/mol in EP_I_) (Table S4). This can be explained by the EP_I_ conformation shielding R413 from solvent interactions, thereby strengthening its coulombic network. R413 structural changes were also partially stabilised by Q410, whose side-chain approached R413 by rotating by 28.5° away from dA8’ (Fig. 3B). The altered EP_I_ BIR lock conformation substantially altered the unpaired bubble, increasing its volume by 12.3 Å^3^ compared to the dark state (Fig. 3B) due to all bubble-adjacent bases (dG5, dG8, dC6’, dA7’, dA8’, and dC9’) receding. According to our simulations, and potentially due to changes in the R413 interaction network, these alterations had an overall destabilising effect on the *Cr*aCRY-DNA complex (binding free energies of -112.7±0.96 kcal/mol for dark vs. -109.3±0.80 kcal/mol for EP_I_).

Further analysis of EP_I_ revealed the molecular basis for coordination of base repair with BIR remodelling. Within the active site, the newly repaired dT6 π-stacked with W401, pushing the latter by 0.6 Å towards BIR residues F407 and F408 (Fig. 3B). The F408 side-chain rotated by 26°, retracting towards the protein and moving out of the unpaired bubble (Fig. 3B). This change was relayed along the BIR loop via the S409 backbone and induced the observed conformational changes in Q410 and R413 (Fig. 3B).

In summary, our findings suggest that 64PL complex dissociation follows a concerted mechanism by which 6-4PP repair status is relayed towards BIR via dT6-W401 stacking within the active site. We propose that synchronisation between the active site and BIR underlies base release order, with dT7 exiting the active site first, followed by dT6. Early dT6-W401 interactions remodelled the BIR lock triad (Q410/F412/R413), which in turn tightened BIR-dT7 bonds (Fig. 3B). We suggest that the resulting increased affinity of dT7 for BIR *vs.* the active site constitutes an important driving force for base flipping into the unpaired bubble with concomitant BIR lock release.

### Conservation of *Cr*aCRY BIR elements leading to the EP_I_ intermediate

To understand to what degree *Cr*aCRY’s EP_I_-based complex release mechanism was applicable to other members of the photolyase/cryptochrome superfamily (PCSf), we performed a phylogenetic analysis of the BIR region. As BIR loops are not highly conserved between photolyase classes (18), we concentrated on the eukaryotic 64PL/aCRY subclass (51) to which *Cr*aCRY belongs, revealing that residues F407 and F408 (Fig. 3B), responsible for cross-talk between the active site and BIR in EP_I_, are highly conserved (Fig. S13). Meanwhile, the BIR lock triad (Q410/F412/R413) was less conserved within the broad eukaryotic 64PL/aCRY subclass (Fig. S13A), but fully conserved among bifunctional aCRYs only (Fig. S13B). This complements prior reports that bifunctional aCRYs, *i.e.* those retaining 64PL activity, could be distinguished from purely photosensory aCRYs by substitution of R413 with histidine, decreasing DNA binding affinity (23). In conclusion, a phenylalanine dyad and a lock triad required for coupling DNA repair status to DNA binding affinity in *Cr*aCRY are highly conserved in eukaryotic 64PLs and bifunctional aCRYs, suggesting that the molecular mechanism described here can be generalised for functional photolyases within the eukaryotic 64PL/aCRY subclass.

### Linking post-repair complex dissociation and the thermodynamics of photolyase-DNA interactions

How photolyases distinguish between damaged and non-damaged DNA has remained puzzling until now (13). Previous work has suggested that photolyases may recognise distortions of phosphate-pentose bonds neighbouring the photolesion (52). Others demonstrated that, in the *X. laevis* 64PL, a mix of salt-bridge and CH-π interactions between DNA and R410 (equivalent to R413 in *Cr*aCRY) was essential for complex formation (23). Here, we have shown that post-repair base re-arrangement within the active site results in BIR destabilisation via protein core mediated interactions, yielding the EP_I_ intermediate (Fig. 3B). These findings provide the molecular basis for lowered affinity towards repaired vs. damaged DNA in *Cr*aCRY. With the principle of chemical reversibility in mind, they also suggest a possible molecular mechanism for *Cr*aCRY’s preference for 6-4PP-containing DNA over non-damaged DNA. Here, damage recognition within the helix is not required, but rather, discrimination is controlled by BIR’s inability to lock in the presence of non-damaged DNA. Without a fully locked BIR, a *Cr*aCRY complex with non-damaged DNA may only reach an EP_I_-like state, which is less stable than the *dark* complex, explaining the reported lower affinity of photolyase for non-damaged vs. damaged DNA (53). We therefore conclude that the EP_I_ intermediate thermodynamically couples DNA repair status within the active site to general DNA binding affinity, driving the photolyase non-damaged DNA equilibrium towards the unbound state.

## CONCLUSION

In this work, we used cryo-trapping techniques combined with fixed target serial crystallography to determine the structure of three reaction intermediates in the DNA repair reaction of a 64PL: EP_I_, EP_II_ and [E+P], which fit neatly and sequentially within the post-repair stage of the (6–4)-Photolyase catalytic cycle. Possibly universally to eukaryotic 64PLs, early after repair, BIR is destabilised via long range conformational changes initiated by dT6 within the active site, priming dT7 for active site exit and linking repair status to DNA binding affinity (EP_I_). Later, increased hydration of the still bound dT6 induced further BIR changes which mimicked the observed complex dissociation behaviour of class II photolyases, leading to release of both bases (EP_II_) (14). Coordinated destabilization of BIR with dT6 and dT7 flip-back ultimately lead to partial DNA release from the complex ([E+P]). In combination with the fully reduced, resting structure, these three intermediates provide unprecedented detail into the structural dynamics of 64PL-catalysed DNA repair, opening the door to future structural, time-resolved pump-probe experiments.

## DATA AVAILABILITY

All structures discussed in this manuscript have been made available on the protein data bank (PDB).

## AUTHOR CONTRIBUTIONS

Po-Hsun Wang: Investigation, Methodology, Visualization, Writing – original draft, Writing - review & editing. Yuhei Hosokawa: Methodology, Formal analysis, Software, Visualization, Writing – original draft, Writing - review & editing. Yi-Chia Tseng: Investigation, Visualization, Writing - review & editing. Nicolas Caramello: Data Curation, Methodology, Formal analysis, Software, Visualization, Writing - review & editing. Lars-Oliver Essen: Formal analysis, Funding acquisition, Supervision, Writing – original draft, Writing - review & editing. Junpei Yamamoto: Funding acquisition, Investigation, Methodology, Resources, Supervision, Writing - review & editing. Ming-Daw Tsai: Funding acquisition, Supervision, Writing - review & editing. Manuel Maestre-Reyna: Conceptualization, Data curation, Formal analysis, Funding acquisition, Investigation, Methodology, Project administration, Resources, Software, Supervision, Visualization, Writing – original draft, Writing – review & editing.

## ACKNOWLEDGEMENTS

The authors thank NSRRC (National Synchrotron Radiation Research Center, Taiwan) for access to beamline TPS-07A, where all experiments were carried out. We gratefully acknowledge Dr. Yuji Sugita for providing access to computational resources in his laboratory at RIKEN.

## REFERENCES

1. Chatterjee N. and Walker, G.C. (2017) Mechanisms of DNA damage, repair and mutagenesis. Environ. Mol. Mutagen., 58, 235.

2. LeClerc, J.E., Borden, A. and Lawrence, C.W. (1991) The thymine-thymine pyrimidine-pyrimidone(6-4) ultraviolet light photoproduct is highly mutagenic and specifically induces 3’ thymine-to-cytosine transitions in Escherichia coli. Proc. Natl. Acad. Sci. U. S. A., 88, 9685.

3. Mei, Q. and Dvornyk, V. (2015) Evolutionary History of the Photolyase/Cryptochrome Superfamily in Eukaryotes. PLoS One, 10, e0135940.

4. Essen, L.O. and Klar, T. (2006) Light-driven DNA repair by photolyases. Cellular and Molecular Life Sciences, 63, 1266–1277.

5. Sancar, A. (2003) Structure and function of DNA photolyase and cryptochrome blue-light photoreceptors. Chem. Rev., 103, 2203–2237.

6. Lucas-Lledó, J.I. and Lynch, M. (2009) Evolution of mutation rates: Phylogenomic analysis of the photolyase/cryptochrome family. Mol. Biol. Evol., 26, 1143–1153.

7. Zhang, M., Wang, L. and Zhong, D. (2017) Photolyase: Dynamics and electron-transfer mechanisms of DNA repair. Arch. Biochem. Biophys., 632, 158–174.

8. Wang, J., Du, X., Pan, W., et al. (2015) Photoactivation of the cryptochrome/photolyase superfamily. Journal of Photochemistry and Photobiology C: Photochemistry Reviews, 22, 84–102.

9. Aubert, C., Vos, M.H., Mathis, P., et al. (2000) Intraprotein radical transfer during photoactivation of DNA photolyase. Nature, 405, 586–590.

10. Lacombat, F., Espagne, A., Dozova, N., et al. (2019) Ultrafast Oxidation of a Tyrosine by Proton-Coupled Electron Transfer Promotes Light Activation of an Animal-like Cryptochrome. J. Am. Chem. Soc., 141, 13394–13409.

11. Yan, L., Cao, X., Wang, L., et al. (2024) Dynamics and mechanism of DNA repair by a bifunctional cryptochrome. Proc. Natl. Acad. Sci. U. S. A., 121.

12. Yamamoto, J., Plaza, P. and Brettel, K. (2017) Repair of (6-4) Lesions in DNA by (6-4) Photolyase: 20 Years of Quest for the Photoreaction Mechanism. Photochem. Photobiol., 93, 51–66.

13. Yang, W. (2008) Structure and mechanism for DNA lesion recognition. Cell Res., 18, 184–197.

14. Maestre-Reyna, M., Wang, P.-H., Nango, E., et al. (2023) Visualizing the DNA repair process by a photolyase at atomic resolution. Science, 382.

15. Mees, A., Klar, T., Gnau, P., et al. (2004) Crystal structure of a photolyase bound to a CPD-like DNA lesion after in situ repair. Science, 306, 1789–1793.

16. Franz, S., Ignatz, E., Wenzel, S., et al. (2018) Structure of the bifunctional cryptochrome aCRY from Chlamydomonas reinhardtii. Nucleic Acids Res., 46, 8010–8022.

17. Christou, N.E., Apostolopoulou, V., Melo, D.V.M., et al. (2023) Time-resolved crystallography captures light-driven DNA repair. Science, 382, 1015–1020.

18. Maestre-Reyna, M., Yamamoto, J., Huang, W.-C., et al. (2018) Twist and turn: a revised structural view on the unpaired bubble of class II CPD photolyase in complex with damaged DNA. IUCrJ, 5, 608–618.

19. Kiontke, S., Geisselbrecht, Y., Pokorny, R., et al. (2011) Crystal structures of an archaeal class II DNA photolyase and its complex with UV-damaged duplex DNA. EMBO J., 30, 4437–49.

20. Maul, M.J., Barends, T.R.M., Glas, A.F., et al. (2008) Crystal structure and mechanism of a DNA (6-4) photolyase. Angew. Chem. Int. Ed Engl., 47, 10076–80.

21. Yamada, D., Kadono, A., Maeno, T., et al. (2025) Infrared and ultraviolet spectroscopic characterization of a key intermediate during DNA repair by (6-4) photolyase. Communications Chemistry 2025 8:*1*, **8**, 256-.

22. Yang, C., Yu, Q., Cao, X., et al. (2026) The structures of two intermediates en route to DNA repair within a (6-4) photolyase. *bioRxiv*, 10.64898/2026.11.04.763790.

23. Terai, Y., Sato, R., Yumiba, T., et al. (2018) Coulomb and CH–π interactions in (6–4) photolyase– DNA complex dominate DNA binding and repair abilities. Nucleic Acids Res., 46, 6761–6772.

24. Kort, R., Komori, H., Adachi, S.I., et al. (2004) DNA apophotolyase from Anacystis nidulans: 1.8 Å structure, 8-HDF reconstitution and X-ray-induced FAD reduction. Acta Crystallogr. D Biol. Crystallogr., 60, 1205–1213.

25. Maestre-Reyna, M., Yang, C.H., Nango, E., et al. (2022) Serial crystallography captures dynamic control of sequential electron and proton transfer events in a flavoenzyme. Nat. Chem., 14, 677–685.

26. McPhillips, T.M., McPhillips, S.E., Chiu, H.J., et al. (2002) Blu-Ice and the Distributed Control System: software for data acquisition and instrument control at macromolecular crystallography beamlines. J. Synchrotron Radiat., 9, 401–406.

27. Zander, U., Bourenkov, G., Popov, A.N., et al. (2015) MeshAndCollect: an automated multi-crystal data-collection workflow for synchrotron macromolecular crystallography beamlines. Acta Crystallogr. D Biol. Crystallogr., 71, 2328–2343.

28. Holton, J.M. (2009) A beginner’s guide to radiation damage. J. Synchrotron Radiat., 16, 133–142.

29. Yamashita, K., Hirata, K. and Yamamoto, M. (2018) KAMO: towards automated data processing for microcrystals. 74, 441–449.

30. Kabsch, W. (2010) XDS. Acta Crystallogr D Biol Crystallogr, 66, 125–132.

31. Foadi, J., Aller, P., Alguel, Y., et al. (2013) Clustering procedures for the optimal selection of data sets from multiple crystals in macromolecular crystallography. Acta Crystallogr. D Biol. Crystallogr., 69, 1617–1632.

32. McCoy, A., Grosse-Kunstleve, R., Adams, P., et al. (2007) Phaser Crystallographic Software. J. Appl. Crystallogr., 40, 658–674.

33. Murshudov, G.N., Skubák, P., Lebedev, A.A., et al. (2011) REFMAC5 for the refinement of macromolecular crystal structures. Acta Crystallogr. D Biol. Crystallogr., 67, 355–67.

34. Winn, M.D., Murshudov, G.N. and Papiz, M.Z. (2003) Macromolecular TLS refinement in REFMAC at moderate resolutions. Methods Enzymol, 374, 300–321.

35. Liebschner, D., Afonine, P. V., Baker, M.L., et al. (2019) Macromolecular structure determination using X-rays, neutrons and electrons: Recent developments in Phenix. Acta Crystallogr. D Struct. Biol., 75, 861–877.

36. Emsley, P., Lohkamp, B., Scott, W.G., et al. (2010) Features and development of Coot. Acta Crystallogr D Biol Crystallogr, 66, 486–501.

37. Schmidt, M. (2019) Time-resolved macromolecular crystallography at pulsed X-ray sources. Int. J. Mol. Sci., 20, 1401.

38. Rould, M.A. and Carter, C.W. (2003) Isomorphous Difference Methods. Methods Enzymol., 374, 145–163.

39. Winn, M.D., Ballard, C.C., Cowtan, K.D., et al. (2011) Overview of the CCP4 suite and current developments. Acta Crystallogr. D Biol. Crystallogr., 67, 235–42.

40. Howell, L. and Smith, D. (1992) Normal Probability Analysis. J. Appl. Crystallogr.

41. Case, D.A., Aktulga, H.M., Belfon, K., et al. (2022) Amber 2022.

42. Frisch, M.J., Trucks, G.W., Schlegel, H.B., et al. (2016) Gaussian 16 Revision C.01.

43. Zgarbová, M., Šponer, J., Otyepka, M., et al. (2015) Refinement of the Sugar-Phosphate Backbone Torsion Beta for AMBER Force Fields Improves the Description of Z- and B-DNA. J. Chem. Theory Comput., 11, 5723–5736.

44. Hosokawa, Y., Sato, R., Iwai, S., et al. (2019) Implications of a Water Molecule for Photoactivation of Plant (6-4) Photolyase. Journal of Physical Chemistry B, 123, 5059–5068.

45. Miyamoto, S. and Kollman, P.A. (1992) Settle: An analytical version of the SHAKE and RATTLE algorithm for rigid water models. J. Comput. Chem., 13, 952–962.

46. Essmann, U., Perera, L., Berkowitz, M.L., et al. (1995) A smooth particle mesh Ewald method. J. Chem. Phys., 103, 8577–8593.

47. Miller, B.R., McGee, T.D., Swails, J.M., et al. (2012) MMPBSA.py : An Efficient Program for End-State Free Energy Calculations. J. Chem. Theory Comput., 8, 3314–3321.

48. Maglic, J.B. and Lavendomme, R. (2022) MoloVol: An easy-to-use program for analyzing cavities, volumes and surface areas of chemical structures. J. Appl. Crystallogr., 55, 1033–1044.

49. Delano, W. (2008) The PyMOL molecular graphics system.

50. Zhao, X., Liu, J., Hsu, D.S., et al. (1997) Reaction mechanism of (6-4) photolyase. Journal of Biological Chemistry, 272, 32580–32590.

51. Xu, L., Chen, S., Wen, B., et al. (2021) Identification of a Novel Class of Photolyases as Possible Ancestors of Their Family. Mol. Biol. Evol., 38, 4505–4519.

52. Torizawa, T., Ueda, T., Kuramitsu, S., et al. (2004) Investigation of the cyclobutane pyrimidine dimer (CPD) photolyase DNA recognition mechanism by NMR analyses. J. Biol. Chem., 279, 32950–32956.

53. Husain, I. and Sancar, A. (1987) Binding of E. coli DNA photolyase to a defined substrate containing a single T<>T dimer. Nucleic Acids Res., 15, 1109–1120.

54. Maestre-Reyna, M., Hosokawa, Y., Wang, P.H., et al. (2025) Capturing structural intermediates in an animal-like cryptochrome photoreceptor by time-resolved crystallography. Sci. Adv., 11, eadu7247.

55. Crooks, G.E., Hon, G., Chandonia, J.-M., et al. (2004) WebLogo: A Sequence Logo Generator. Genome Res., 14, 1188–1190.

56. Sievers, F. and Higgins, D.G. (2014) Clustal Omega, accurate alignment of very large numbers of sequences. Methods Mol. Biol., 1079, 105–116.

