## Supplementary Figures 1-13, Supplementary Tables 1-4 for "Structural intermediates reveal long range crosstalk coupling base repair status with DNA release in a (6-4) photolyase"

### SUPPLEMENTARY DATA

#### Supplementary figures

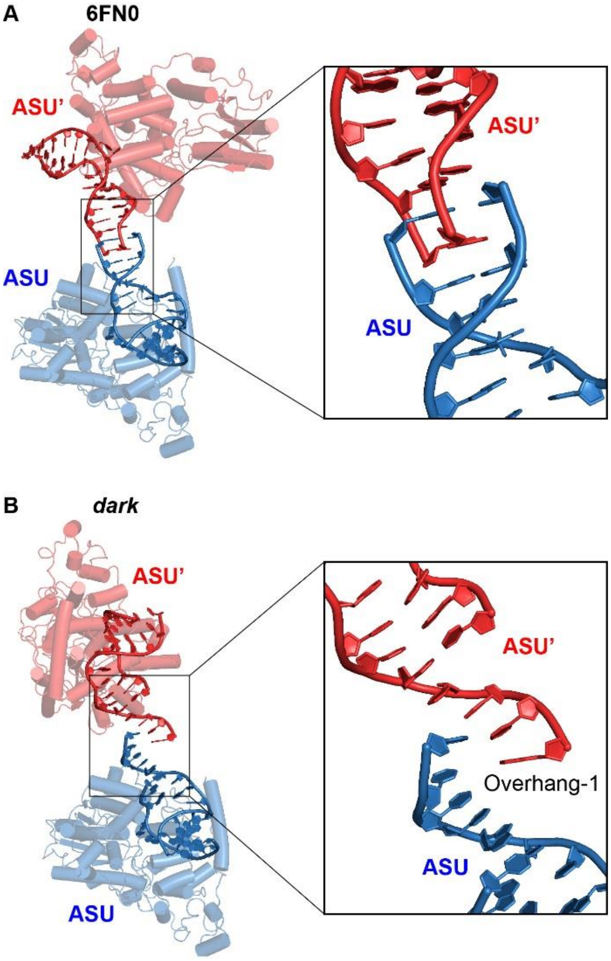



*Supplementary Figure 1 DNA-mediated crystal contacts in different CraCRY-DNA co-crystal structures. (A) Crystal contacts between two different asymmetric units (ASU in blue and ASU’ in red) along the crystal $2_1$ symmetry axis in the previously published 6FN0 structure (16). Here, due to the DNA oligonucleotide design, terminal regions interlock with each other. (B) Crystal contacts between two different asymmetric units (ASU in blue and ASU’ in red) along the crystal $2_1$ symmetry axis in the dark structure presented in the current manuscript. As an alternative strategy to cross-asymmetric unit interlocking, we introduced complementary sticky ends, which markedly improve crystallisation reproducibility.*

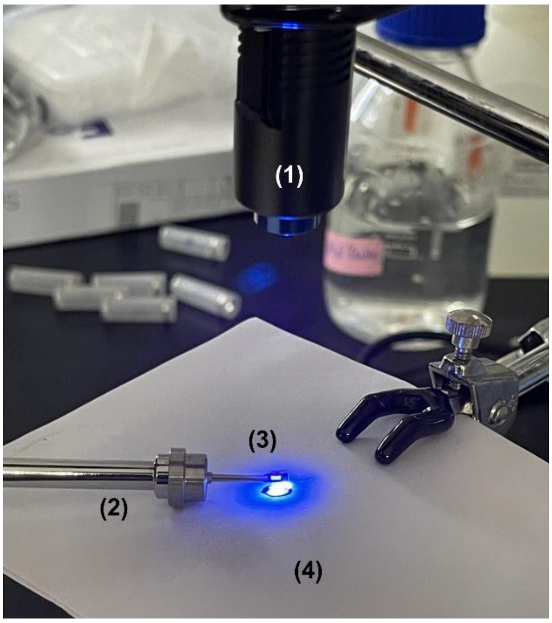


*Supplementary Figure 2 Sample illumination setup. A 5 mW, 405 nm laser pointer light source (1) was mounted 10 cm over a magnetic CrystalWand (Hampton Research) (2) onto which a SWISSMXCM-SPINE holder containing the CraCRY crystal slurry (3) was mounted. For aligning sample to light source, a target indicating the laser position was manually marked on a piece of paper directly below sample position (4). To maintain an accurate distance between sample and light source, the crystalwand handle had been modified by gluing two additional magnets. These acted as attachment points for fixing the crystalwand to a second stand. For illustrative purposes, the picture above was taken under white light. However, during normal operation, all experiments were performed under safety light (650 nm).*

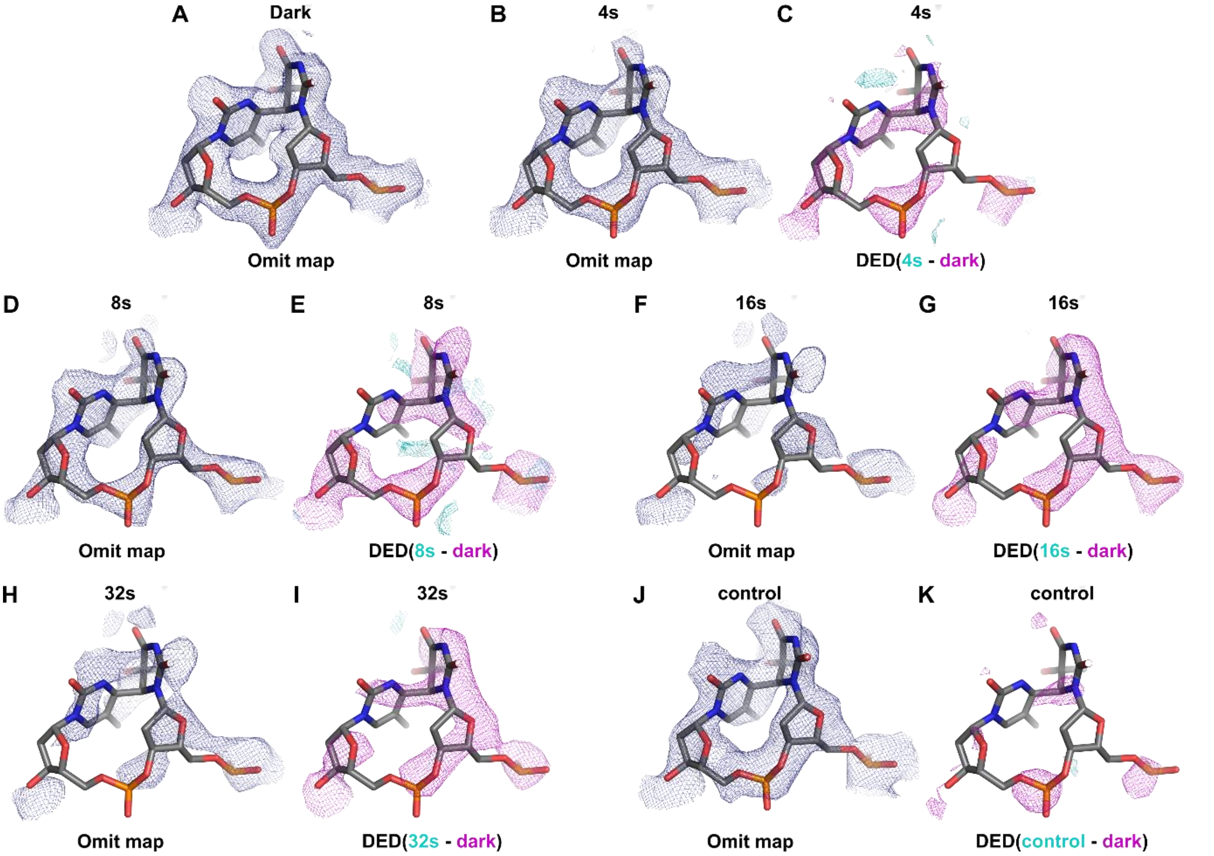


*Supplementary Figure 3 Omit versus difference maps of (6-4)PP under different experimental conditions. 1σ contoured SigmaA weighted Omit maps for each raw dataset (A for dark, B for 4s, D for 8s, F for 16s, H for 32s, J for control) are shown as blue meshes over the dark structure (6-4)PP moiety for orientation (grey stick model). 3.5σ contoured DED maps of each dataset versus dark (C for 4s-dark, E for 8s-dark, G for 16s-dark, I for 32s-dark, K for control-dark) are shown superposed over the dark (6-4)PP moiety for orientation. DED positive density is coloured cyan, while negative magenta.*

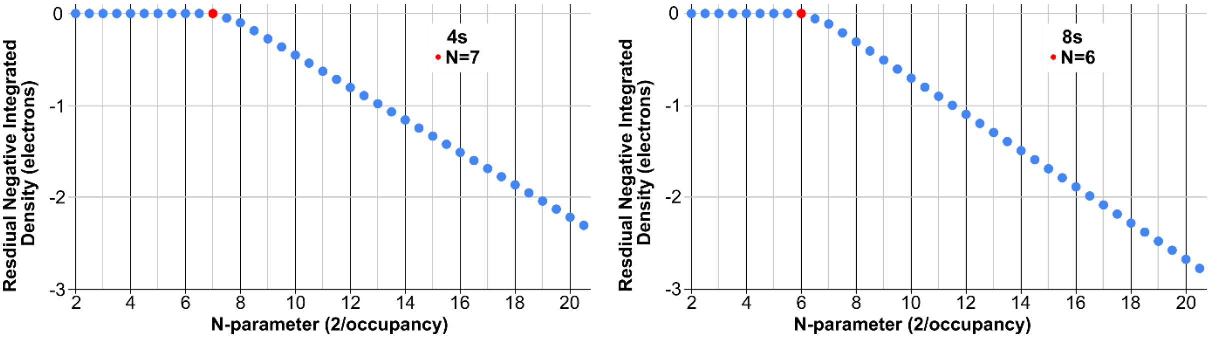


*Supplementary Figure 4. Estimation of the occupancy of the activated fraction in low occupancy activated states by plotting integrated residual negative density values against N-values (N=2/occupancy). (A) Estimation for 4s dataset. (B) Estimation for 8s dataset. In both plots, residual negative integrated densities from the extrapolated structure factor at various N-values (blue dot) were extracted within 1 Å of the C4 position of dT7. The inflection point representing the estimated occupancy is shown in red.*

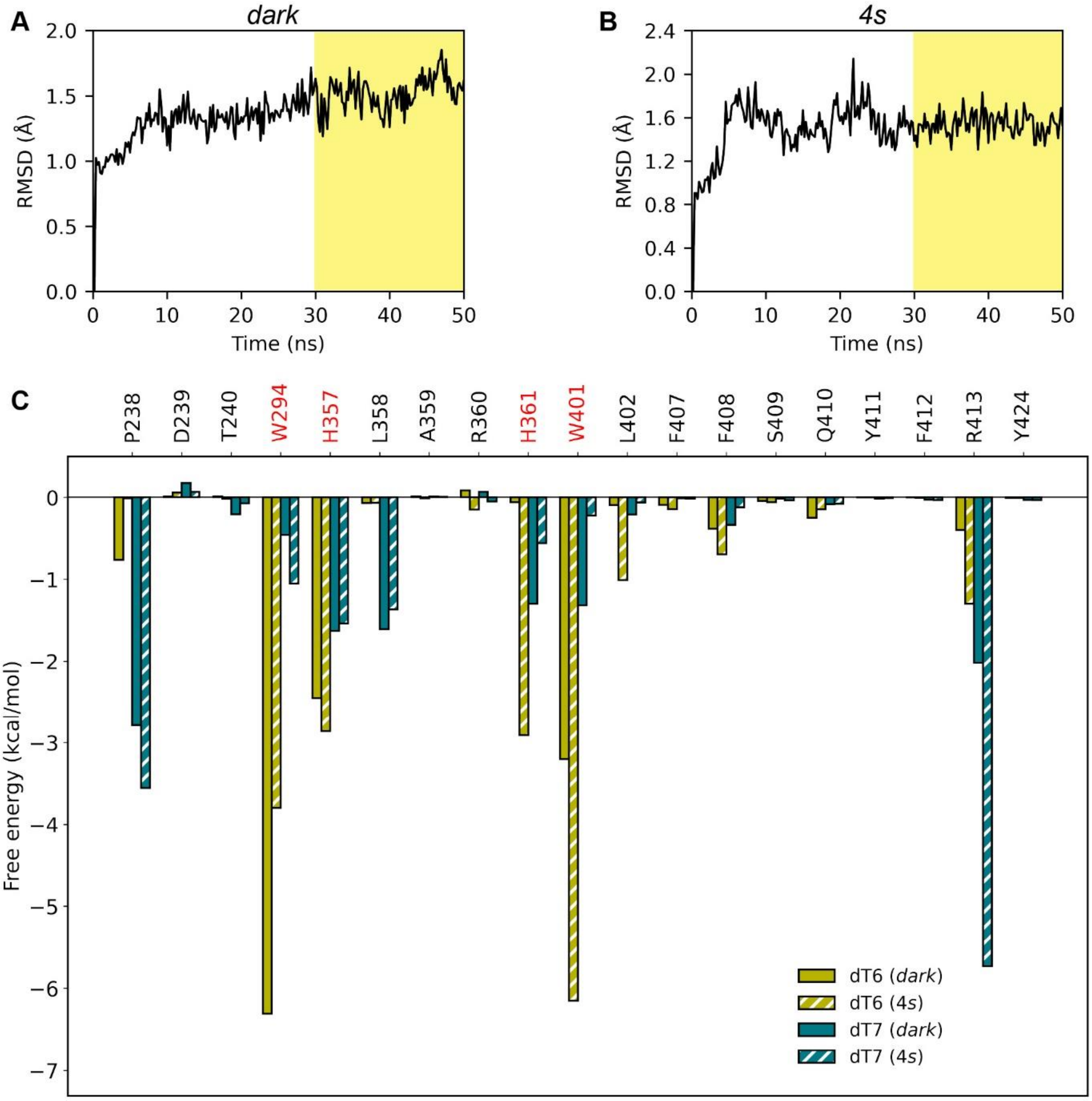



*Supplementary Figure 5 Analysis of molecular dynamics trajectories. (A) RMSD vs. time trajectory for simulations using the dark structure as initial coordinates. Yellow shaded region was subjected to MMPBSA analysis. (B) RMSD vs. time trajectory for simulations using the 4s structure as initial coordinates. Yellow shaded region was subjected to MMPBSA analysis. (C) Bar diagram showing results from MMPBSA analysis, with interaction free energy contribution of individual amino-acids towards dT6 (green bars) and dT7 (blue bars) bases in either the dark (solid bars) or 4s (striped bars) trajectories. Active site residues are marked in red.*

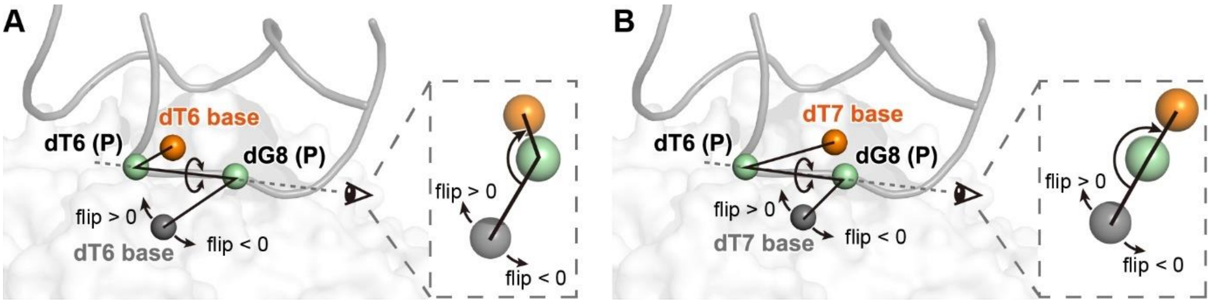



*Supplementary Figure 6 Definition of the dT6 flip angle (A) and dT7 flip angle (B). In both cases, a dihedral angle was defined between the centre of mass of the dark thymine ring (grey sphere), the dG8 and dT6 phosphate atoms (green*

*spheres) and the centre of mass of the thymine ring in the cryotrapped structure (orange sphere). To facilitate orientation, we define rotation towards the unpaired bubble as resulting in positive flip angle values, while negative for the opposite direction.*

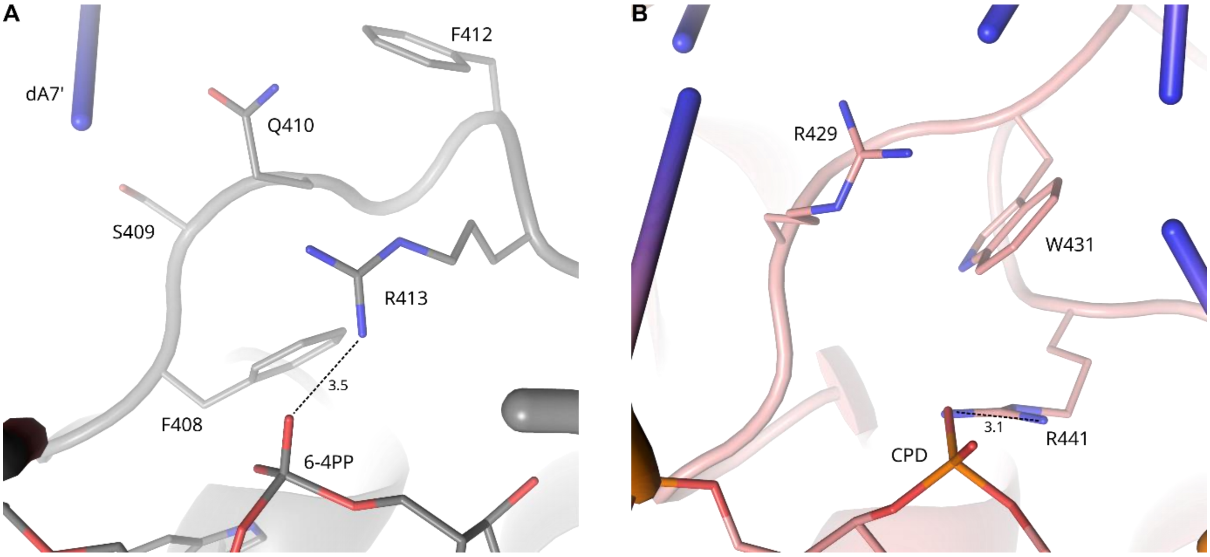



*Supplementary Figure 7 Comparison between bubble intruding regions (BIR). BIR of 64PL CraCRY (A) is shown next to that of class II CPDPL MmCPDII (B). In both panels, protein and DNA backbone is shown as a cartoon representation, while significant residue side-chains as stick models. Photolesion (6-4PP and CPD) are also depicted by stick models.*

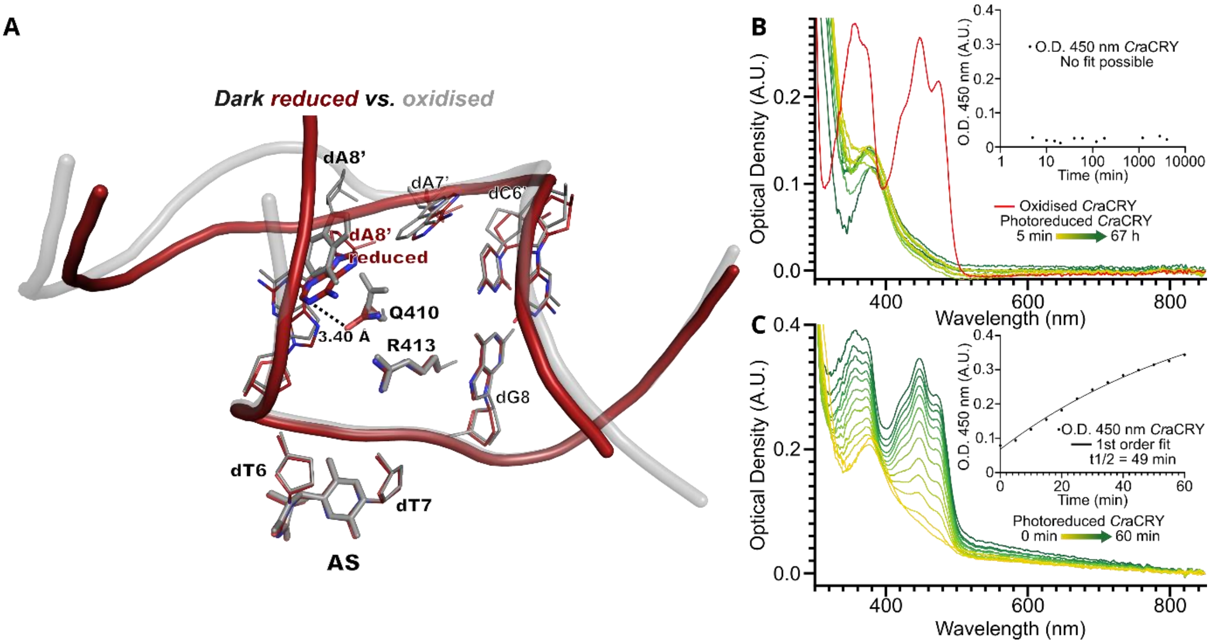



*Supplementary Figure 8: The fully reduced, dark adapted CraCRY structure. (A) Superposition of DNA backbones, unpaired bubbles and BIR residues between the oxidised and reduced CraCRY structures (grey and red, respectively). Despite lack of isomorphism between the two crystal forms (Table S3) inducing slightly different DNA crystal contacts, structures remain highly similar, especially within the active site (AS), unpaired bubble and bubble intruding region. (B) UV/Vis spectra of anaerobically photoreduced CraCRY over time. Untreated CraCRY spectrum showed the characteristic peaks of oxidised FAD (red trace), while upon photoreduction, spectral changes remained for at least 67 hours (yellow to green traces). The inset shows the (lack of) emergence of optical density at 450 nm, a characteristic band of oxidised FAD. (C) UV/Vis spectra of anaerobically photoreduced CraCRY exposed to atmospheric oxygen. Photoreduced CraCRY presented the typical fully*

*reduced spectrum initial (yellow trace) but within sixty minutes of exposure, it had become fully oxidised (green). Inset shows oxidation kinetics followed by optical density increase at 450 nm.*

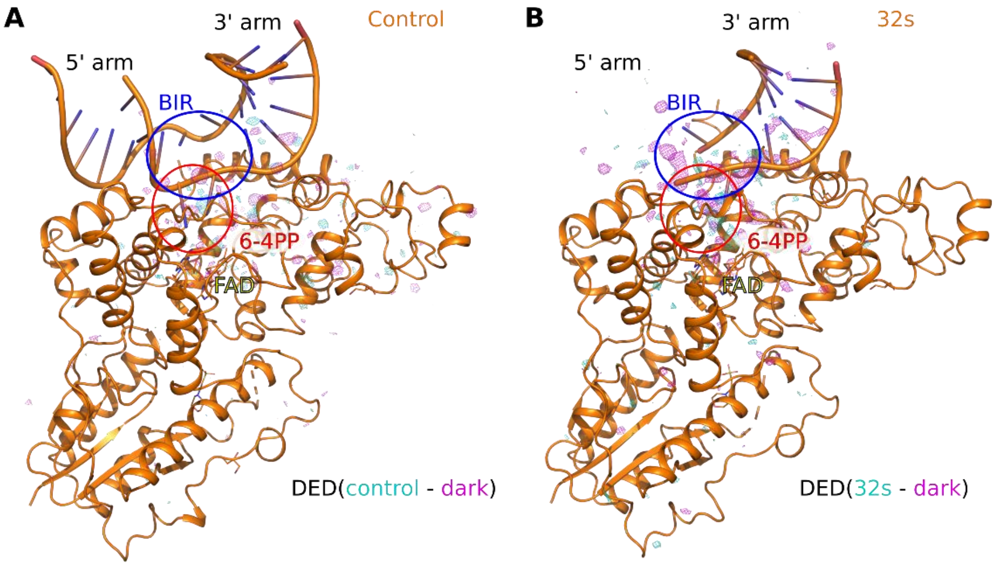



*Supplementary Figure 9 Overall structural changes in control (A), and 32s (B). Protein and DNA moieties for each individual illuminated structure are shown in orange in the same orientation as in Fig. 1C, and are superposed over dark (grey). Additionally, 3.5σ contoured DED maps are shown with positive values in cyan, while negative in magenta.*

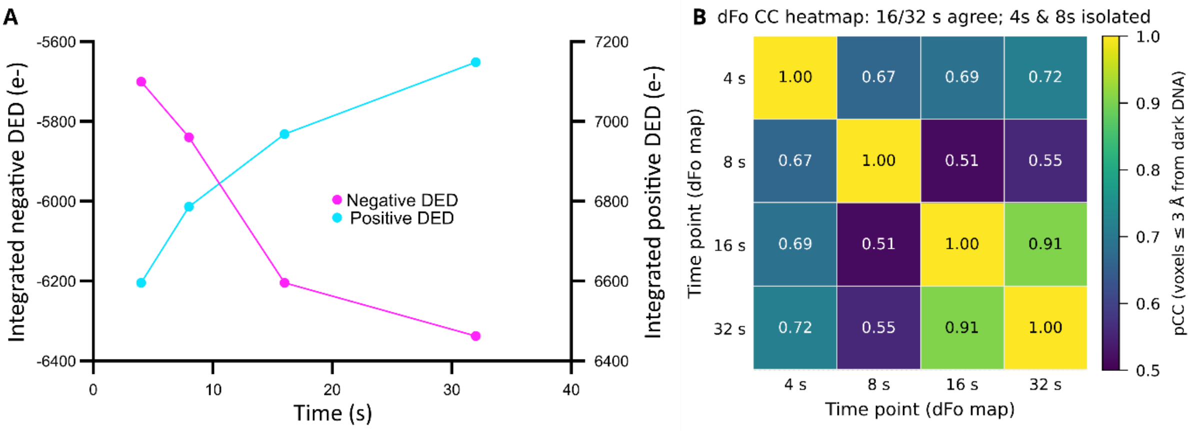



*Supplementary Figure 10 Quantitative difference electron density (DED) analysis. (A) Time-dependent accumulation of positive (cyan) and negative (magenta) DED within 3 Å of the double stranded DNA molecule. DED within 3 Å of each atom pertaining to the dark-adapted coordinates of the double stranded DNA was extracted from each map. (B) Pair-wise correlation map for DNA DED features. Pair-wise correlation coefficients (CC) between datasets are colour-coded in the heatmap. To construct the correlation map, density was extracted as in (A) followed by calculating per-voxel correlation coefficient as previously described (54) .*

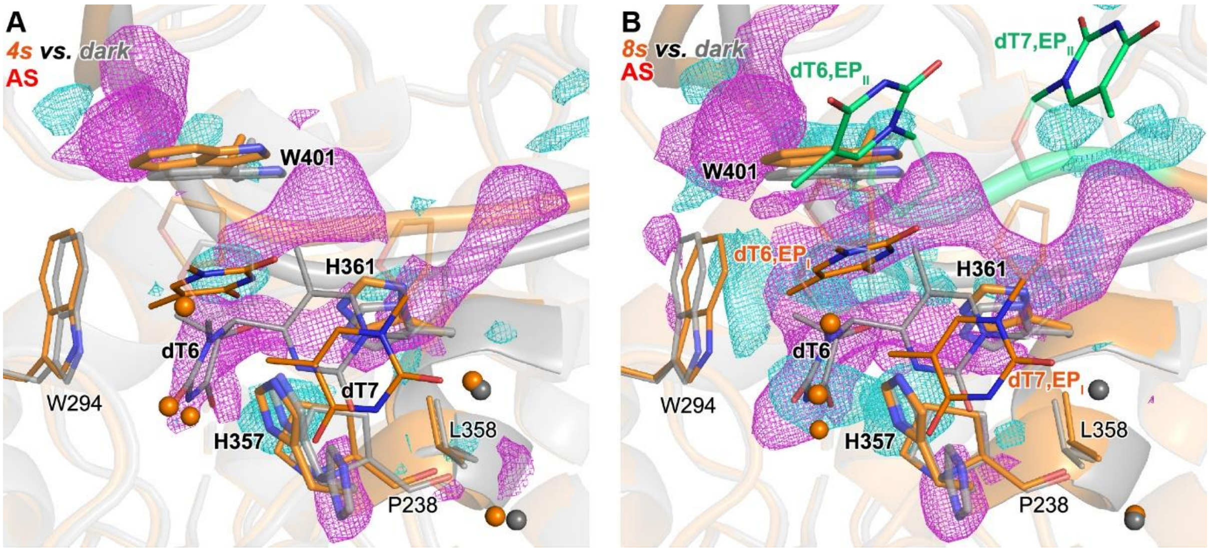


*Supplementary Figure 11 Active site view of 4s and 8s structures including DED maps. (A) 4s (orange) vs. dark (grey) comparison. DNA and protein backbone are shown as cartoons, with relevant residue sidechains as stick models. Water molecules associated with 4s are depicted as orange spheres, while those associated to dark as grey spheres. 3.5σ contoured DED(4s-dark) map is superposed over the structures with positive peaks in cyan and negative ones in magenta. (B) 8s ($EP_I$ conformers in orange, $EP_{II}$ conformers in green) vs. dark (grey) comparison. All elements of the panel are presented as in (A). Panel orientation corresponds to Fig. 2B.*

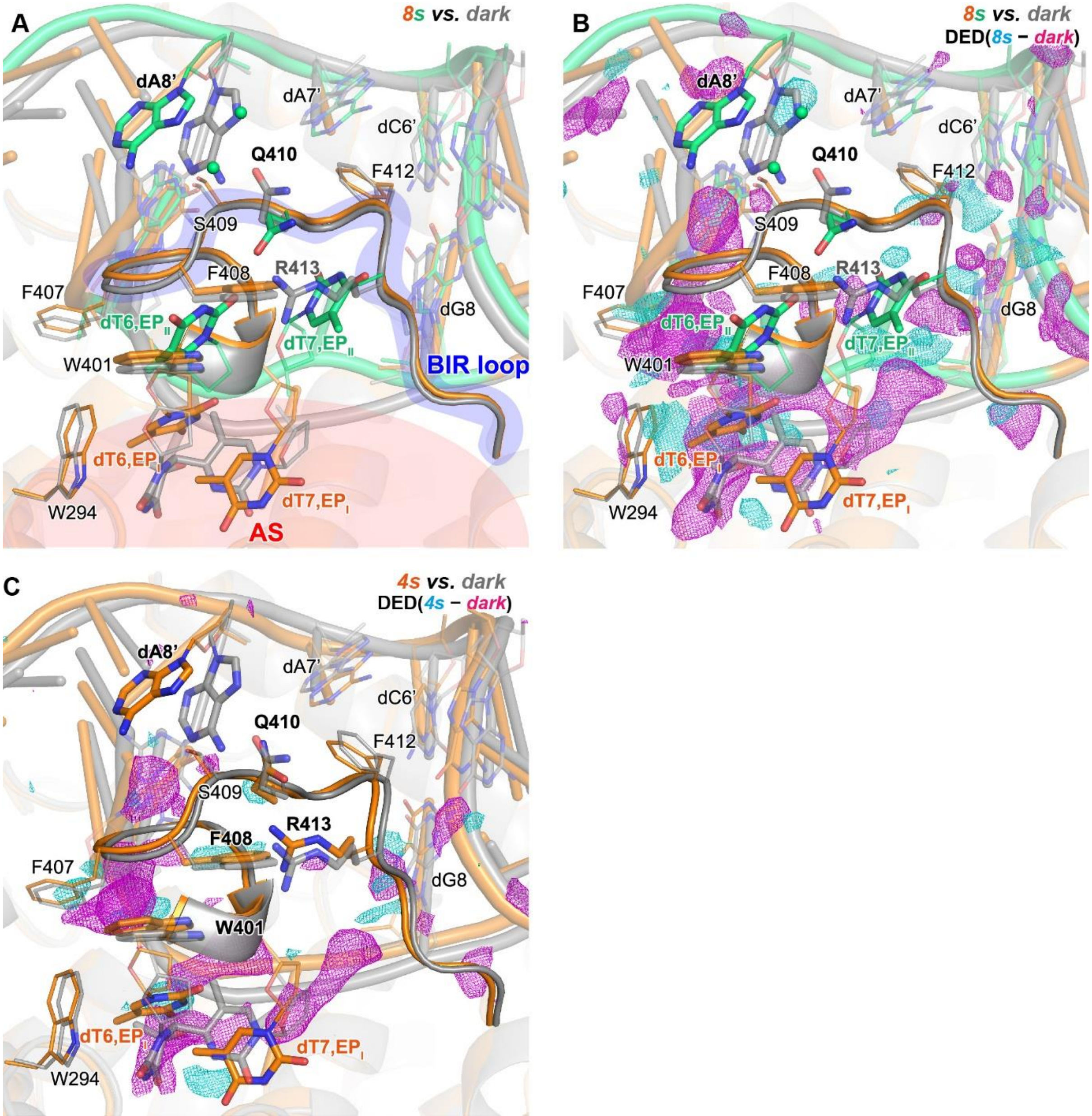



*Supplementary Figure 12 BIR and unpaired bubble view of 4s and 8s structures including DED maps. (A) 8s (orange and green) vs. dark (grey) comparison. Since 8s contained both the $EP_I$ and $EP_{II}$ intermediates, $EP_I$ conformers are coloured orange, while $EP_{II}$ ones are green. DNA and protein backbone are shown as cartoons, with relevant residue sidechains as stick models. Water molecules associated with 8s are depicted as green spheres, while those associated to dark as grey spheres. (B) 8s DED map. $3.5\sigma$ contoured DED(8s-dark) map is superposed over the structures as in (A). DED positive peaks are shown in cyan, while negative ones in magenta. (C) 4s (orange) vs. dark (grey) comparison with DED map. All elements of the panel are presented as in (B). Panel orientation corresponds to Fig. 3.*

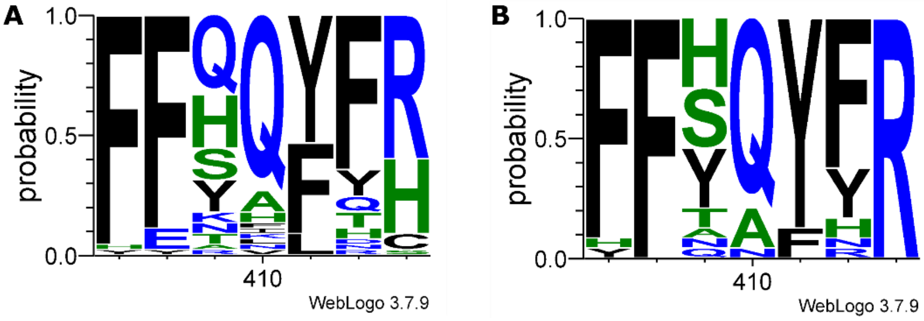



*Supplementary Figure 13 WebLogo of BIR region. WebLogo (55) was generated with a clustal omega multiple sequence alignment (56) based on either (A) 45 representative sequences of the eukaryotic 64PL/aCRY subclass or (B) the subset with confirmed photolyase/cryptochrome bifunctional activity, as defined in previously published data (51). The height at each position corresponds to the abundance of the corresponding residue. Letter colouring follows the default WebLogo 3 hydrophobicity-dependent scheme, with hydrophilic amino-acids in blue, neutral in green, and hydrophobic in black.*

### Supplementary tables

| Name | Sequence |
| --- | --- |
| Original | `5’-CAGCGGT64TGCCGTG-3’`<br>`3’-GTCGCCA ACGGCAC-5’` |
| Short DNA | `5’-CGCGGT64TGCCGTG-3’`<br>`3’-GCGCCA ACGGCAC-5’` |
| Overhang-1 | ` 5’-AGCGGT64TGCCGTG-3’`<br>`3’-GCTCGCCA ACGGCAC-5’` |
| Overhang-2 | ` 5’-CGCGGT64TGCCGTG-3’`<br>`3’-GCGCGCCA ACGGCAC-5’` |

*Supplementary Table 1 DNA oligonucleotides used during co-crystallisation screening. The two thymines involved in 6-4PP lesion are represented by T64T. Complementary oligonucleotide is shown below its 6-4PP-containing oligonucleotide. Three different strategies were pursued here. Original corresponds to the same sequence used in (16). Short DNA aimed to avoid the cross-over crystal contact observed in 6FN0 (Fig. S1) (16) by removing the affected nucleotides completely. Overhang 1 and 2 replaced the affected cross-over nucleotides by a sticky end still capable of interactions across asymmetric unit, but without the energy penalty of destabilising the DNA helix. From these, Overhang-1 presented a more labile 5’ end compared to Overhang-2. Finally, we obtained our best crystallisation conditions with Overhang-1.*

| Illumination time (s) | LED nominal power output (mW) | Focal spot ($cm^2$) | Energy density ($J/cm^2$) | Holder area ($cm^2$) | Energy per holder (mJ) |
| --- | --- | --- | --- | --- | --- |
| 4 | 5 | 0.2 | 0.10 | 0.04 | 4.1 |
| 8 | | | 0.20 | | 8.1 |
| 16 | | | 0.41 | | 16.3 |
| 32 | | | 0.81 | | 32.6 |

*Supplementary Table 2 Energy dosage of each sample. Energy density was calculated as nominal power output multiplied per illumination time and divided by focal spot size. Energy per holder, i.e. the energy dosage received in total by all crystals on the sample holder, was calculated by multiplying energy density by holder area.*

| **Structure ID** | dark | dark-reduced | 4s | 8s | 16s | 32s | Control |
|---|---|---|---|---|---|---|---|
| **PDB code** | | | | | | | |
| Space group | $P4_32_12$ | | | | | | |
| Unit cell (a, b, c)* | 189.29, 189.29, 45.99 | 184.79, 184.79, 45.92 | 189.29, 189.29, 45.99 | 189.01, 189.01, 46.15 | 188.14, 188.14, 45.98 | 187.45, 187.45, 45.91 | 187.96, 187.96, 45.98 |
| Processing statistics | | | | | | | |
| Number of indexed crystals | 379 | 359 | 323 | 396 | 401 | 51 | 387 |
| Resolution range (Å) | 47.37-2.14 (2.25-2.14) | 46.20-1.90 (2.02-1.90) | 45.91-2.12 (2.27-2.12) | 44.84-2.20 (2.33-2.20) | 18.45-2.2 (2.33-2.20) | (2.65-2.50) | 47.03-2.35 (2.45-2.35) |
| Completeness (%) | 100 (100) | 100 (100) | 100 (100) | 100 (100) | 100 (100) | 99.9 (100) | 100 (100) |
| Unique reflections | 46985 (6424) | 63268 (10444) | 48025 (8724) | 43001 (6659) | 42669 (6606) | 29066 (4552) | 35101 (4026) |
| Multiplicity | 191.8 (187.0) | 70.5 (69.1) | 135.9 (133.1) | 209.7 (207.2) | 226.9 (227.6) | 28.40 (28.31) | 53.7 (53.8) |
| CC1/2 | 98.9 (75.5) | 99.6 (46.0) | 99.3 (50.7) | 98.5 (42.3) | 99.6 (71.0) | 95.9 (53.6) | 97.8 (72.7) |
| I/σ | 17.60 (2.41) | 11.25 (1.01) | 10.55 (1.46) | 12.32 (1.10) | 18.34 (1.71) | 6.15 (1.2) | 7.32 (1.07) |
| Wilson B factor | 22.04 | 29.82 | 25.69 | 38.64 | 38.51 | 34.44 | 29.47 |
| Refinement statistics | | | | | | | |
| Estimated occupancy (%) | 100 | 100 | 28.5 | 33.3 | 100 | 100 | <2%[‡] |
| N-parameter | N/A | N/A | 7 | 6 | N/A | N/A | N/A |
| Resolution range (Å) | 47.37-2.14 (2.196-2.14) | 34.31-1.90 (1.95-1.90) | 45.91-2.4 (2.47-2.4) | 44.84-2.5 (2.58-2.5) | 18.45-2.2 (2.25-2.2) | 45.46-2.5 (2.589-2.5) | 46.99-2.3 (2.382-2.3) |
| Unique reflections | 44393 (3242) | 60015 (4375) | 33414 (2716) | 29648 (2645) | 42499 (2579) | 29005 (2452) | 33230 (2420) |
| Rwork | 0.1831 (0.2350) | 0.1821 (0.3350) | 0.2394 (0.3265) | 0.2542 (0.3753) | 0.1905 (0.2772) | 0.2085 (0.2819) | 0.2066 (0.3420) |
| Rfree | 0.2339 (0.2630) | 0.2132 (0.3460) | 0.2737 (0.3240) | 0.2788 (0.4110) | 0.2273 (0.3400) | 0.2467 (0.3057) | 0.2544 (0.3480) |
| Ramachandran outliers | 0.21 | 0 | 0.21 | 0.21 | 0 | 0 | 0.41 |
| RMS (bonds, Å) | 0.011 | 0.008 | 0.007 | 0.006 | 0.002 | 0.01 | 0.007 |
| RMS (angles, deg) | 1.633 | 1.653 | 0.92 | 0.75 | 0.57 | 0.71 | 1.41 |
| Average B factor | 40.97 | 48.43 | 38.83 | 50.74 | 58.57 | 41.43 | 55.24 |

*Supplementary Table 3 Processing and refinement statistics. Data are provided for merged multi-crystal datasets. Parameters in parenthesis correspond to the highest resolution shell. * $α=β=γ=90°$. [‡] Because control showed negligible DED signal (below 2% occupancy), the dataset was not extrapolated and was refined as dark.*

| | **Binding free energy (kcal/mol)** |
|---|---|

| **Simulation trajectory** | **Total *Cr*aCRY-DNA** | **Total dT6** | **Total dT7** | **R413-dT7** | **R413-dG8** |
| --- | --- | --- | --- | --- | --- |
| Dark | -112.7±0.96 | -4.19±0.11 | -1.07±0.07 | -2.02±0.07 | -5.91±0.07 |
| *4s* | -109.3±0.80 | -3.29±0.10 | -0.92±0.14 | -5.73±0.35 | -16.63±0.15 |

*Supplementary Table 4 Binding free energies calculated via MMPBSA from molecular dynamics trajectories.*
